# Rationally Designed Targeted Degraders of Cyclin T1 Constrain Transcription Elongation and Cause Tumour Cell Apoptosis

**DOI:** 10.64898/2026.12.07.771840

**Authors:** Laura Blenkarn, Janice W. Neng, Pamela J.E. Rowling, Camilla Ascanelli, Adam J. Reid, Adam Seaton, Rowda Dahir, Richard Butler, Laura S. Itzhaki, Catherine H. Wilson

## Abstract

Widespread genomic alterations in tumours often lead to the disruption of downstream transcriptional programmes. Therefore, targeting transcriptional dependencies, such as the positive transcription elongation factor b (P-TEFb) complex, comprising CDK9 and cyclin T1, offers a compelling intervention. However, conventional small-molecule CDK9 inhibitors often lack selectivity and are associated with dose-limiting toxicities. Here, we describe the rational design of biological proteolysis-targeting chimeras (bioPROTACs) that selectively target cyclin T1 for proteasomal degradation. By integrating E3 ubiquitin ligases with a bipartite recruitment domain derived from the P-TEFb binding partners AFF4 and HIV-TAT, we achieve efficient depletion of both tagged and endogenous cyclin T1. We show that cyclin T1 degradation leads to the concurrent destabilisation of CDK9 and a reduction in RNA Polymerase II phosphorylation. Phenotypically, these bioPROTACs induce robust cell cycle arrest at multiple checkpoints, reduce transcription, and trigger apoptosis in lung cancer models. Our results demonstrate that targeted cyclin T1 degradation represents a potent strategy for disrupting transcriptional addiction in tumour cells and establish bioPROTACs as a modular platform to interrogate and prioritise additional cyclin family members for future drug discovery.

## Introduction

Cyclin-dependent kinases (CDKs) regulate diverse fundamental biological processes, and dysregulation of CDK activity underpins numerous diseases^1^, particularly cancer^2^, making CDKs one of the most intensively pursued target classes in drug discovery^3^. Despite decades of investment, most CDK-directed therapeutics rely on inhibition of highly conserved ATP-binding pockets within the catalytic kinase domain. While successful examples exist, including CDK4/6 inhibitors in breast cancer, active-site targeting frequently presents significant challenges, including limited selectivity, off-target activity, dose-limiting toxicities and the emergence of resistance mechanisms^4,5^. These limitations reflect the structural homology across the CDK family and more broadly throughout the kinome.

An alternative and largely unexplored strategy is to target the regulatory cyclin subunits that associate with CDKs. Cyclins determine many of the properties of CDK complexes, including activation state, substrate specificity, subcellular localisation, and biological function^4^. In contrast to the highly conserved catalytic domains of CDKs, cyclins display substantially greater sequence diversity and contain unique protein-interaction surfaces that could enable selective targeting of individual cyclins and specific CDK-cyclin complexes^5^. Therapeutically, this creates opportunities to achieve levels of specificity that are difficult to obtain through conventional kinase inhibition^6,7^. Moreover, because many CDKs are intrinsically unstable in the absence of their cyclin partner, targeting cyclins has the potential to induce co-degradation of both components of the complex, thereby suppressing catalytic and non-catalytic functions simultaneously^8^.

Targeted protein degradation (TPD) provides an attractive framework through which to realise a cyclin targeting strategy^9^. Unlike occupancy-driven inhibitors, degraders harness endogenous protein-clearance machineries to eliminate target proteins, producing sustained target suppression while potentially requiring lower levels of drug exposure. Importantly, degradation can remove all functions of a target protein, including scaffolding and regulatory activities that are inaccessible to catalytic inhibitors^10^. Several proteolysis targeting chimeras (PROTACs) and molecular glues targeting CDK9 have emerged^11–15^, and although these molecules have demonstrated encouraging biological activity^11,16^, challenges remain including suboptimal selectivity, pharmacokinetic complexity including subcellular location and whether CDK9 occupies an active chromatin-bound or inactive 7SK-bound reservoir, safety concerns, and the intrinsic limitations associated with targeting highly conserved kinase domains^17^.

We reasoned that degradation of cyclin subunits may provide a complementary and potentially superior route to modulating CDK function. By exploiting structurally distinct cyclin surfaces, cyclin-directed degraders could achieve enhanced complex selectivity, reduce off-target activity and simultaneously destabilise associated CDKs. More broadly, this approach establishes a platform for interrogating and therapeutically exploiting vulnerabilities across the CDK-cyclin network. Because cyclins govern diverse transcriptional and cell-cycle complexes, successful targeting of one cyclin provides a framework that can be extended to additional family members and disease settings. The development of cyclin-targeted degraders therefore represents not just a strategy against a single target but a potentially generalisable therapeutic platform.

Biological (bio)PROTACS represent a highly modular platform with proteome-wide applicability^18,19^; the integration of protein engineering, AI-driven computational modelling and high-throughput screening allows for the rapid development of bespoke binders for traditionally hard-to-drug targets^20–23^. Furthermore, the genetic encodability and peptidic nature of bioPROTACs means that many more targets can be accessed than those amenable to small-molecule ligands and enables the recruitment or expression of a diverse array of E3 ubiquitin ligases^24,25^, thereby expanding the landscape of degradative machineries beyond those accessible to small-molecule ligands. These programmable frameworks are further catalysed by a diversifying repertoire of delivery modalities including encapsulated nucleic acids, recombinant viral vectors, and cell-penetrating peptides which allow for the transient or stable ectopic expression of molecules across a broad range of target tissues. Thus, by combining engineered binders with diverse E3 ubiquitin ligases, bioPROTACs can rapidly establish proof-of-concept efficacy, identify target vulnerabilities and prioritise the most promising cyclin family members for subsequent development using small-molecule or biologic therapeutics.

As an example of this broader strategy, we focused on cyclin T1, the principal regulatory partner of CDK9 within positive transcription elongation factor b (P-TEFb)^26^. P-TEFb is a master regulator of transcriptional elongation and has emerged as a critical dependency in multiple cancers characterised by transcriptional addiction^27,28^. Genetic and pharmacological studies have demonstrated the importance of CDK9-cyclin T1 activity in maintaining oncogenic transcriptional programmes, including those controlled by MYC^29,30^. Modulation of P-TEFb activity has been investigated using non-selective CDK9 inhibitors, which have shown promising anti-tumour activity in pre-clinical cancer models^31^. However, these inhibitors lack selectivity due to ATP binding pocket homology, require continuous occupancy due to reversible binding, and exhibit dose-limiting toxicities. Selective CDK9 inhibitors, such as AZD4573, VIP152, KB-0742, PRT2527, and GFH009, have been developed, but these largely remain in early Phase 1/2 clinical trials for haematological malignancies, have failed due to safety concerns or have shifted to combination therapy due to their limited therapeutic window^11,32^. Furthermore, sustained CDK9 inhibition has been shown to induce compensatory MYC upregulation^33^.

Degradation of cyclin T1 could offer several advantages over targeting CDK9 beyond enhanced selectivity, including: (1) reduced dose-limiting toxicities, because cyclin T1 levels are low in somatic cells and often overexpressed in tumours^26,29,34^; (2) higher potency, where cyclin T1 degradation should lead to destabilisation of CDK9 (compared with CDK9-targeting PROTACs which rarely lead to concurrent degradation of cyclin T1 leaving transcriptionally competent cyclin T1 and facilitating pharmacological rebound^11,34–36^); (3) prevention of compensatory/resistance mechanisms due to the dismantling of the kinase-independent functions of P-TEFb and inhibition of BRD4-dependent MYC compensatory upregulation^37^.

Here, we use cyclin T1 as a proof-of-principle target to test whether selective degradation of a regulatory cyclin subunit can dismantle an oncogenic CDK complex and generate therapeutically relevant phenotypes. We show that bioPROTACs designed based upon natural binding partners to cyclin T1 can reduce the protein levels of cyclin T1 via the proteasomal degradation. We find that bioPROTAC-mediated degradation of cyclin T1 induces concomitant loss of CDK9, suppresses RNA polymerase II (RNA Pol II) phosphorylation and transcriptional output, and impairs cancer cell growth. These findings establish cyclin-directed degradation as a viable strategy for targeting transcriptional dependencies and provide a conceptual framework for extending cyclin-targeted therapeutic approaches across the broader CDK-cyclin family.

## Results

### CyclinT1-eGFP can be directed for degradation by chimeric E3s

To address whether cyclin T1 can be targeted for degradation, we generated stable, doxycycline-inducible, cyclin T1-eGFP and eGFP HEK 293 cell lines (**Supplemental Figure 1A and B**) to enable efficient screening for chimeric E3 ubiquitin ligases capable of cyclin T1-eGFP degradation (**Figure 1A**). A panel of bioPROTACs was tested (**Supplemental Table 1**). These are comprised of chimeric E3 ubiquitin ligases in which the natural substrate-binding domain of the E3’s substrate recognition subunit was replaced by a nanomolar-affinity anti-GFP nanobody^38^. The E3s used were chosen because they were structurally well-characterised and had previously been shown to be effective in TPD^24,25^. Each construct was designed to encode mCherry at the C-terminus, preceded by a T2A site, allowing for evaluation of successful transfection and bioPROTAC expression to be determined (**Figure 1B**).

**Figure 1.**
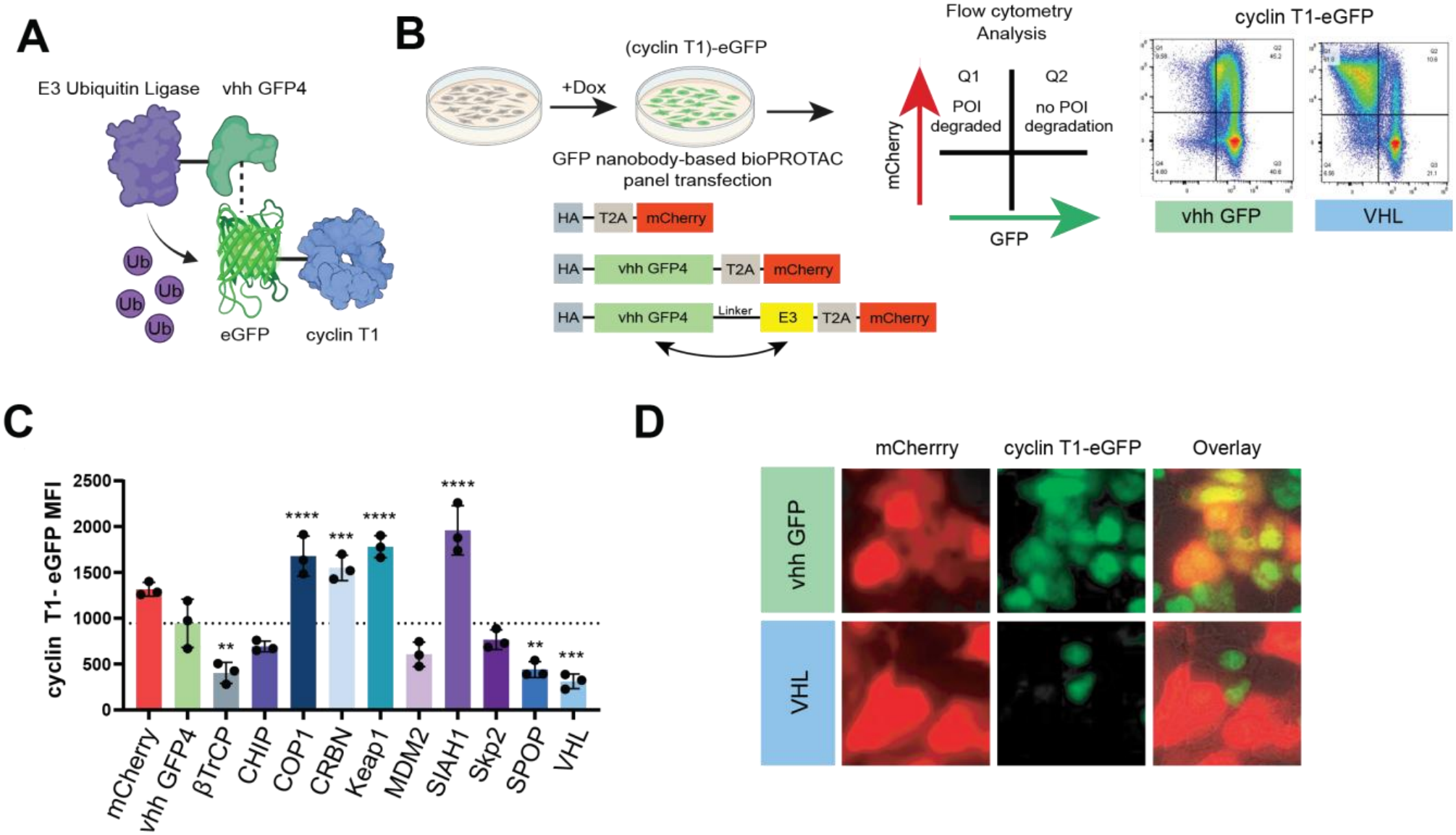
Screening GFP nanobody-based bioPROTACs for degradation of cyclin T1-eGFP. **A.** Image indicating screen design whereby multiple E3 ligase polypeptides are linked to an anti-GFP nanobody (vhh GFP4) to assess potential degradation of cyclin T1-eGFP fusion protein. **B.** Schematic diagram of assay (left). Flow cytometry analysis of cells stably expressing eGFP or cyclin T1-eGFP 48 hours after transfection with a panel of GFP-targeting bioPROTACs. Representative flow plots (right) are gated into quadrants. Increased mCherry expression on the y axis indicates successful transfection and decreased GFP signal on the x axis indicates degradation. **C.** Mean fluorescent intensity (MFI) obtained following analysis of flow cytometry data. Dunnett’s multiple comparisons test indicates significant differences between degraders and vhh GFP4. Error bars indicate mean ± SD of n = 3 independent biological repeats. Significance values: ** = P≤0.01; *** = P≤0.001; **** = P≤0.0001; compared with vhh GFP4, mCherry = 0.0538; βTrCP = 0.0023; CHIP = 0.3181; COP1 = <0.0001; CRBN = 0.0007; Keap1 = <0.0001; MDM2 = 0.092; SIAH1 = <0.0001; SKP2 = 0.6963; SPOP = 0.0046; VHL = 0.0004. **D.** Representative microscopy images of cyclin T1-eGFP cells treated with VHL bioPROTAC and control. Images were collated using Fiji.

Following DNA transfection into doxycycline-treated cyclin T1-eGFP and eGFP HEK 293 cells, the panel of eGFP-targeting bioPROTACs were screened for their ability to degrade eGFP and cyclin T1-eGFP by flow cytometry (**Figure 1B, Supplemental Figure 1C and D**). Cyclin T1-eGFP levels reduced significantly following treatment with βTrCP, SPOP and VHL-based bioPROTACs (by -57%, -54% and -67% respectively) compared to transfection with a construct encoding the GFP-nanobody without an E3 domain (**Figure 1C, Supplemental Figure 1D**). Interestingly, increased cyclin T1-eGFP was observed for COP1- (+78%) CRBN- (+63%), Keap1- (+89%) and SIAH1- (+107%)-based bioPROTACs, perhaps due to stabilisation of cyclin T1-eGFP by the nanobody. Similar results were observed for the eGFP control cell line (**Supplemental Figure 1E**). A secondary screen of chimeric E3 ubiquitin ligases was carried out by live-cell microscopy (**Figure 1D, Supplemental Figure 1F**) which confirmed efficient degradation by βTrCP, SPOP and VHL-based chimeras. Cyclin T1-eGFP degradation by VHL-, βTrCP-, SPOP-, and MDM2-based bioPROTACs was confirmed to be via the proteasome through treatment with the proteasome inhibitor carfilzomib (CFZ), which rescued cyclin T1-eGFP levels (**Supplemental Figure 2A and B**). These results indicate that cyclin T1-eGFP can be degraded by bioPROTACs, and this assay-format is a suitable model in which to test candidate cyclin T1 recruitment domains, alongside validated E3s.

### Natural peptide binders can be exploited for the degradation of cyclin T1-GFP and endogenous cyclin T1

Next, to replace the GFP-nanobody we designed cyclin T1 binders (**Figure 2A**) derived from its partner proteins (**Supplemental Table 2**). We chose well-characterised partners that use small sub-domains to interact with cyclin T1; thus, we focused on AFF4, TAT, and Hexim1. Based upon the non-overlapping co-operative cyclin T1-binding regions of TAT and AFF4^39,40^, we designed four peptides comprising either AFF4 (long; aa2-73), TAT (aa1-48), or a fusion of AFF4 (short; aa27-69 or long; aa2-73) and TAT (aa1-48) joined by a GS linker to fill the 9.7 Å space between the termini identified in the crystal structure of CDK9-cyclin T1-AFF4-TAT complex ^40^ (**Figure 2B)**. Lastly, a Hexim1 peptide based upon its cyclin T1-targeting binding domain (TBD), containing an N-terminal coiled-coil region (aa255-315) and a C-terminal coiled-coil region (aa319-359) separated by a GGD ‘stammer’ (aa316-318), was also designed^41,42^. The rationally designed peptides were cloned into the VHL, SPOP (the two most productive E3 ligase degraders of cyclin T1), and CHIP-based bioPROTACs in place of the anti-GFP nanobody (**Figure 2C**), alongside ‘binder-only’ controls, comprising the cyclin T1-binding peptides without an E3 ligase. Mammalian expressions of the bioPROTAC and controls were verified by western blot in HEK 293 cells (**Supplemental Figure 3A**). All proteins were detected at their expected molecular weights, with the exception of TAT-based constructs, which could not be detected; consequently, the TAT-based bioPROTACs were not tested further. Using flow cytometry, cyclin T1-eGFP protein levels were determined following DNA transfection with the bioPROTACs. No changes in eGFP intensity were observed for AFF4- and Hexim1-based bioPROTACs, indicating that they do not induce degradation of cyclin T1-eGFP. Cyclin T1-eGFP intensity was significantly reduced for short AFF4-TAT and long AFF4-TAT fused to VHL (-28% and -26%, respectively) and SPOP (-28% and - 27%, respectively) (**Figure 2D and Supplemental Figure 3B**). Immunoprecipitation assays confirmed that short AFF4-TAT-VHL and long AFF4-TAT-VHL interact with cyclin T1 and its binding partner CDK9. Immunoprecipitation of Elongin B (ELOB), a core component of the cullin-2-RING complex, mediating ubiquitination by VHL^43^ (**Supplemental Figure 3C**), was also observed, confirming that these novel rationally designed bioPROTACs bind to their intended target proteins.

**Figure 2.**
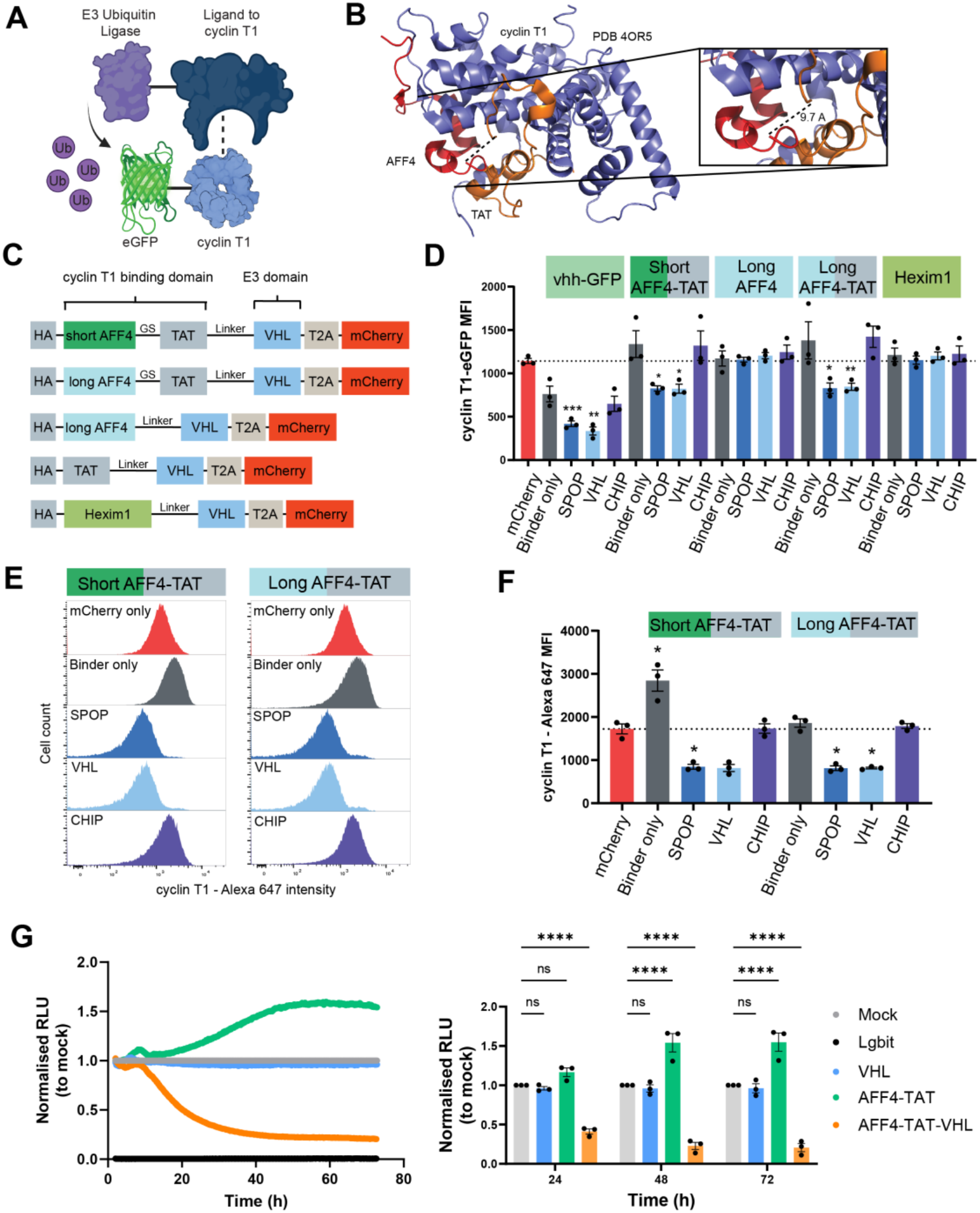
Design and screening of bioPROTACs for cyclin T1 recruitment. **A.** Image indicating experimental screen design whereby multiple E3 ligase peptides are fused to cyclin T1-binding domains to assess degradation of cyclin T1-eGFP fusion protein **B.** Crystal structure (PDB 4OGR) of AFF4 (aa27-69) and TAT (aa1-48) in complex with cyclin T1 (CDK9 hidden for clarity). **C.** Example of bioPROTAC construct design showing screened cyclin T1-binding domains combined with VHL. **D.** Flow cytometry analysis of a combinatorial screen of candidate cyclin T1 recruitment domains combined with different E3 domains on cyclin T1-eGFP cells. Error bars indicate mean ± SEM of n = 3 independent biological repeats. Dunnett’s multiple-comparisons test indicates significant differences between degraders and the controls. Significance values: compared with mCherry, vhh GFP4 = 0.1037; vhh GFP4-SPOP = 0.0005; vhh GFP4-VHL = 0.0043; vhh GFP4-CHIP = 0.0549; short AFF4-TAT = 0.746; short AFF4-TAT-SPOP = 0.0127; short AFF4-TAT-VHL = 0.0229; short AFF4-TAT-CHIP = 0.8529; long AFF4 = 0.9997; long AFF4-SPOP = 0.9936; long AFF4-VHL = 0.2949; long AFF4-CHIP = 0.624; long AFF4-TAT = 0.8433; long AFF4-TAT-SPOP = 0.0494; long AFF4-TAT-VHL = 0.0076; long AFF4-TAT-CHIP = 0.4586; Hexim1 = 0.7959; Hexim1-SPOP = >0.9999; Hexim1-VHL = 0.3282; Hexim1-CHIP = 0.8425. **E.** Representative histograms of endogenous cyclin T1 levels in bioPROTAC treated cells measured by flow cytometry. **F.** Quantitation of bioPROTACs effects on levels of endogenous cyclin T1. Error bars indicate mean ± SEM of n = 3 independent biological repeats. Dunnett’s multiple comparisons test indicates significant differences between degraders and the controls. Significance values: compared with mCherry, short AFF4-TAT = 0.0422; short AFF4-TAT-SPOP = 0.0338; short AFF4-TAT-VHL = 0.0624; short AFF4-TAT-CHIP = >0.9999; long AFF4-TAT = 0.956; long AFF4-TAT-SPOP = 0.04; long AFF4-TAT-VHL = 0.037; long AFF4-TAT-CHIP = 0.9897. **G.** 72-hour time course of luminescence signal in HEK 293 cells (left) stably expressing HiBiT-cyclin T1 and LgBiT, after transfection with an mRNA encoding VHL, AFF4-TAT and AFF4-TAT-VHL bioPROTAC. Quantification (right) of luminescence signal at 24-, 48- and 72-hour post-transfection across four mRNA transfection groups. Error bars are presented as mean ± SEM of n = 3 independent biological repeats. Statistical significance was assessed by two-way ANOVA. Significance values: compared with mock at 24 hours, VHL = 0.9601; AFF4-TAT = 0.1084; AFF4-TAT-VHL<0.0001. At 48 hours: VHL = 0.9602; AFF4-TAT<0.0001; AFF4-TAT-VHL<0.0001. At 72 hours: VHL = 0.9602; AFF4-TAT =<0.0001; AFF4-TAT-VHL<0.0001. Significance values: ns = P>0.05; * = P≤0.05; ** = P≤0.01; *** = P≤0.001; **** = P≤0.0001.

To progress beyond tagged versions of cyclin T1, the ability of the bioPROTACs to degrade endogenous cyclin T1 was tested through transient transfection of HEK 293 cells and subsequent flow cytometry analysis (**Figure 2E and F**). Transfection of either short- AFF4-TAT-SPOP or long- AFF4-TAT-SPOP and long- AFF4-TAT-VHL resulted in a significant decrease in cyclin T1. Notably, transfection of short AFF4-TAT increased cyclin T1 signal, suggesting that the binder-only control interacts with and may stabilise cyclin T1, perhaps interfering with the natural degradation machinery. To gain insight into the kinetics of bioPROTAC-induced degradation of cyclin T1, a HEK 293 cell line was engineered to express both HiBiT-cyclin T1 and LgBiT; HiBiT and LgBiT interact to form Nanoluc and luminesce upon substrate treatment^44^, which can be used to provide a live measurement of HiBiT-cyclin T1 protein levels. Modified (mod)-RNA expressing VHL, long AFF4-TAT and long AFF4-TAT-VHL (referred to subsequently as AFF4-TAT and AFF4-TAT-VHL) were constructed and transiently transfected onto the cells. Significant degradation of HiBiT-cyclin T1 was observed after 24 hours and maintained until the end timepoint of 72 hours **(Figure 2G and H**). Stabilisation of HiBiT-cyclin T1 was again observed with treatment of the AFF4-TAT binder control.

### Cyclin T1 degradation reduces rates of cell cycling and decreases colony formation

We sought to confirm the ability of degraders to deplete cyclin T1 in the disease-relevant non-small cell lung cancer (NSCLC) cell line, A549. AFF4-TAT-VHL was used together with AFF4-TAT (binder only) and VHL (E3 only) controls, and their sequences were inserted into a lentiviral plasmid that allows control of expression through doxycycline treatment (**Supplemental Figure 4A**). Constitutive GFP expression allowed successfully transduced clones to be identified, and individual clones to be sorted by flow cytometry, then propagated into separate populations (**Supplemental Figure 4B and C**). Following doxycycline induction, immunoblot analysis revealed a clear reduction in the abundance of cyclin T1 and CDK9 from 16 hours, with decreased levels maintained up to 72 hours (**Figure 3A and B, Supplemental Figure 4D**). Notably, cyclin T2 levels were not affected by bioPROTAC expression **(Supplemental Figure 4E**), which was expected because HIV-TAT has been shown to be only capable of binding to cyclin T1^45^. Total and S2 CTD phosphorylated (productively transcribing) RNA Pol II also decreased over the same time course when expressing AFF4-TAT and more significantly AFF4-TAT-VHL (**Figure 3A, Supplemental Figure 4D**). The AFF4-TAT binder-only condition led to an increase in cyclin T1 and CDK9 protein from 16 hours and 24 hours post doxycycline treatment (**Figure 3A, Supplemental Figure 4D**), mirroring the protein stabilisation effects seen in the HiBiT-cyclin T1 assays (**Figure 2F**) and by flow cytometry (**Figure 2G)**. Cyclin T1 degradation was rescued across multiple time points following treatment with CFZ, again confirming degradation was via the proteasome (**Figure 3B**).

**Figure 3.**
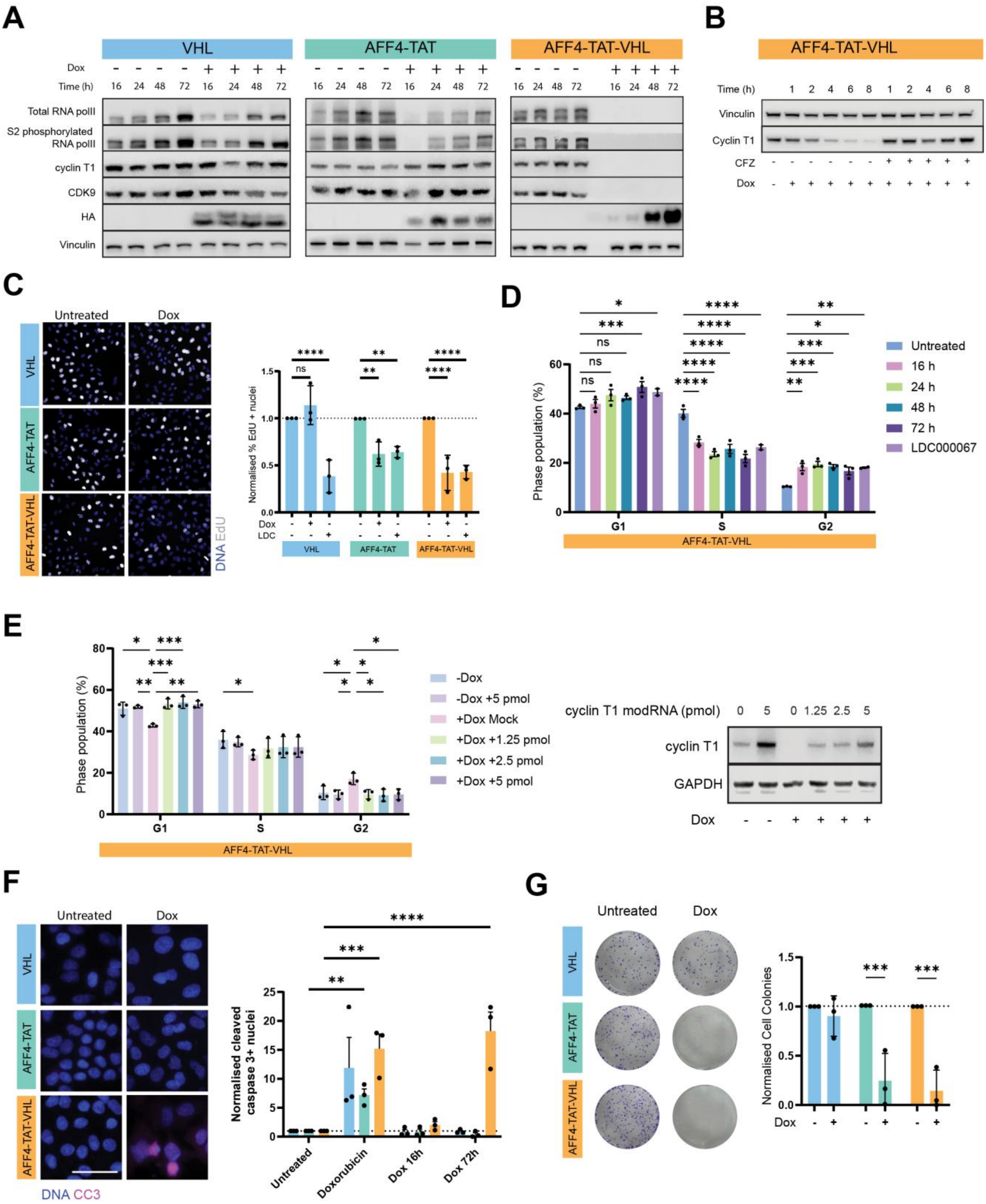
AFF4-TAT-VHL-mediated cyclin T1 degradation induces cell cycle arrest and apoptosis and is rescued by cyclin T1 re-expression. **A.** Western blot analysis of Dox-inducible A549 cells lines after 16, 24, 48 and 72 hours of induction of VHL, AFF4-TAT and AFF4-TAT-VHL expression. **B.** Western blot analysis of Dox-inducible A549 AFF4-TAT-VHL cells line after 1, 2, 4, 6 and 8 hours of bioPROTAC induction with or without proteasome inhibition using CFZ (20 μM). **C.** EdU incorporation assay in A549 VHL, AFF4-TAT and AFF4-TAT-VHL cells following 16 hours Dox treatment with or without the CDK9 inhibitor LDC000067 (20 μM). EdU-positive nuclei were detected using Alexa Fluor® 647 (grey) and total nuclei were counterstained with Hoechst (blue). Quantification is shown as the fraction of EdU-positive nuclei relative to total nuclei. Error bars indicate mean ± SEM of n = 3 independent biological repeats. Dunnett’s multiple-comparisons test indicates significant differences between each treatment (Dox or LDC000067) and the untreated controls. Significance values: compared with respective untreated controls, VHL Dox-induced = 0.5474; VHL LDC000067-treated<0.0001; AFF4-TAT Dox-induced = 0.004043; AFF4-TAT LDC000067 LDC000067-treated = 0.0075; AFF4-TAT-treated = 0.0075; AFF4-TAT-VHL Dox-induced<0.0001; AFF4-TAT-VHL LDC000067-treated<0.0001. **D.** Cell cycle distribution of A549 AFF4-TAT-VHL cells treated with Dox for 16, 24, 48 and 72 hours. LDC000067 was used as a positive control. Error bars indicate mean ± SEM of n = 3 independent biological repeats. Dunnett’s multiple-comparisons test indicates significant differences between each treatment (Dox or LDC000067) and the untreated controls. Significance values: compared with untreated controls, G1 phase: 16-hour Dox-induced = 0.9492; 24-hour Dox-induced = 0.0675; 48-hour Dox-induced = 0.2137; 72-hour Dox-induced = 0.0007; LDC000067-treated = 0.0322. S phase: 16-hour Dox-induced<0.001; 24-hour Dox-induced<0.001; 48-hour Dox-induced<0.001; 72-hour Dox-induced<0.001; LDC000067-treated<0.001. G2 phase: 16-hour Dox-induced = 0.0010; 24-hour Dox-induced = 0.0002; 48-hour Dox-induced = 0.0006; 72-hour Dox-induced = 0.0106; LDC000067-treated = 0.0049. **E.** Rescue of cell cycle progression upon cyclin T1 re-expression (left). A549 AFF4-TAT-VHL cells were treated with or without Dox for 6 hours, followed by transfection with increasing amounts of cyclin T1 modRNA. Cells were collected after 24 hours of induction and analysed by flow cytometry after DAPI staining. Representative immunoblot (right) and corresponding cell cycle profiles are shown. Error bars indicate mean ± SEM of n = 3 independent biological repeats. Dunnett’s multiple-comparisons test indicates significant differences between each treatment and the untreated controls. Significance values: compared with respective untreated controls, G1 phase: untreated (-Dox) = 0.0115; -Dox + 5 pmol cyclin T1 modRNA = 0.0046; Dox-induced (+Dox) + 1.25 pmol = 0.0009; +Dox + 2.5 pmol = 0.0004; +Dox + 5 pmol = 0.0012. S phase: -Dox = 0.0291; -Dox + 5 pmol cyclin T1 modRNA = 0.0775; +Dox + 1.25 pmol = 0.5874; +Dox + 2.5 pmol = 0.4533; +Dox + 5 pmol = 0.4449. G2 phase: -Dox = 0.0479; -Dox + 5 pmol cyclin T1 modRNA = 0.0211; +Dox + 1.25 pmol = 0.0230; +Dox + 2.5 pmol = 0.0147; +Dox + 5 pmol = 0.0224. **F.** Representative images and quantification of cleaved caspase-3 staining (pink), DNA (blue) in A549 VHL, AFF4-TAT and AFF4-TAT-VHL cells treated with Dox and doxorubicin for 16 hours and 72 hours. Scale bar is 50 µm. Error bars indicate mean ± SEM of n = 3 independent biological repeats. Dunnett’s multiple-comparisons test indicates significant differences between each treatment (Dox or LDC000067) and the untreated controls. Significance values: compared with respective untreated controls, VHL: doxorubicin-treated at 16 hours = 0.0020; Dox-induced at 16 hours = 0.9998; Dox-induced at 72 hours>0.9999. AFF4-TAT: doxorubicin-treated at 16 hours = 0.0913; Dox-induced at 16 hours>0.9999; Dox-induced at 72 hour = 0.9998. AFF4-TAT-VHL: doxorubicin-treated at 16 hours = 0.0001; Dox-induced at 16 hours = 0.9669; Dox-induced at 72 hours<0.0001. **G.** Colony formation assay of A549 cell lines 7-10 days after Dox treatment. Representative images and quantification are shown. Error bars indicate mean ± SEM of n = 3 independent biological repeats. Šídák’s multiple-comparisons test indicates significant differences between each treatment (Dox or LDC000067) and the untreated controls. Significance values: compared with respective untreated controls, VHL Dox-induced = 0.8640; AFF4-TAT Dox-induced = 0.0003; AFF4-TAT-VHL Dox-induced = 0.0001. Significance values: ns = P>0.05; * = P≤0.05; ** = P≤0.01; *** = P≤0.001; **** = P≤0.0001.

To evaluate the downstream phenotypic effects of cyclin T1 degradation, proliferation assays were performed for 16 hours using EdU incorporation as an S-phase marker. Induction of AFF4-TAT-VHL reduced the proportion of S-phase cells by 50% relative to untreated controls, comparable to LDC000067, a CDK9 inhibitor (**Figure 3C**). Interestingly, whereas no cyclin T1 degradation was observed following AFF4-TAT binder-only control expression (**Figure 3A**), AFF4-TAT decreased the S-phase population by 40%. VHL alone did not alter cell cycle distribution. Further cell cycle analysis by flow cytometry confirmed these results (**Supplemental Figure 5A and B**). Both AFF4-TAT-VHL- and AFF4-TAT-expressing cells also displayed a reduction in mitotic cells assessed by phosphorylated histone H3 (PHH3) immunofluorescence (**Supplemental Figure 5C**), together indicating that AFF4-TAT, although not degrading cyclin T1, may be causing inhibition of cyclin T1 function. Detailed analysis of the bioPROTAC cell cycle phase over 72 hours indicated blockage at multiple cell-cycle checkpoints; after 16 hours of doxycycline treatment, cyclin T1 degradation leads to G2 arrest and a decrease in S-phase, followed by further arrest in G1 after 72 hours (**Figure 3D**). To confirm that the checkpoint block was a direct result of cyclin T1 degradation, we performed a rescue experiment where degraded cyclin T1 was replaced with ectopic cyclin T1 via mRNA transfection 6 hours after doxycycline addition. Overexpression of cyclin T1 was able to rescue the G2-checkpoint block (**Figure 3E**).

We progressed to investigate whether the bioPROTAC causes apoptosis. Doxorubicin, a DNA-damaging anthracycline, was used as a positive control. Initially at 16 hours after induction of bioPROTAC expression, no increase in apoptosis was observed, but after 72 hours, a significant increase in cleaved caspase 3 (CC3) positive cells was measured (**Figure 3F**). To investigate longer-term effects on cell growth, cell colony formation assays were performed. Pronounced reductions in the number of colonies formed were observed with AFF4-TAT-VHL (85.6%) and AFF4-TAT (76.4%) induction (**Figure 3G**).

### Cyclin T1 degradation reduces promoter-proximal pause release and global transcription

We reasoned that degradation of cyclin T1 would reduce the rate of promoter-proximal pause (PPP) release of RNA Pol II. Therefore, we performed CUT&RUN analysis, enriching for DNA in complex with total RNA Pol II (**Supplemental Figure 6A and B**). During the harvesting protocol for CUT&RUN, an antibody is bound to DNA that, in turn, recruits MNase which cleaves DNA either side of the antibody. Thus, the length of released DNA fragments gives insight to the size of the complex surrounding the antibody. Miura and collegues^46^ have previously demonstrated that different fragment lengths of DNA obtained by MNase cleavage during CUT&RUN using RNA Pol II antibodies capture different transcriptional states. Of note, small fragments of 40-120 bp form an initiation peak by the transcriptional start site (TSS) whilst RNA Pol II in pre-initiation (-250 bp to +50 bp) and PPP (+75bp to +300 bp) peaks mostly result in fragment lengths of 120-270bp (**Supplemental Figure 6C**). Larger fragments, greater than 440 bp, are typically associated with actively transcribing RNA Pol II along the gene body. A reduction in PPP release rate is expected after cyclin T1 degradation which may result in a change in the ratio between the pre-initiation and proximal-pause peaks. Without release into productive elongation, RNA Pol II has been observed to remain in the paused state for up to 15 minutes, whereas PPP release is more rapid^47,48^. We compared this ratio after 8 hours of doxycycline-induced expression of VHL, AFF4-TAT and AFF4-TAT-VHL, and LDC000067 treatment **(Figures 4A and B, Supplemental Figures B and D)**. Without treatment, a negative ratio, with more pre-initiation than PPP RNA Pol II, was observed. Cyclin T1 degradation by AFF4-TAT-VHL and inhibition by both AFF4-TAT and LDC000067 shifted this ratio positive, where there was more RNA Pol II in the paused state than pre-initiation.

**Figure 4.**
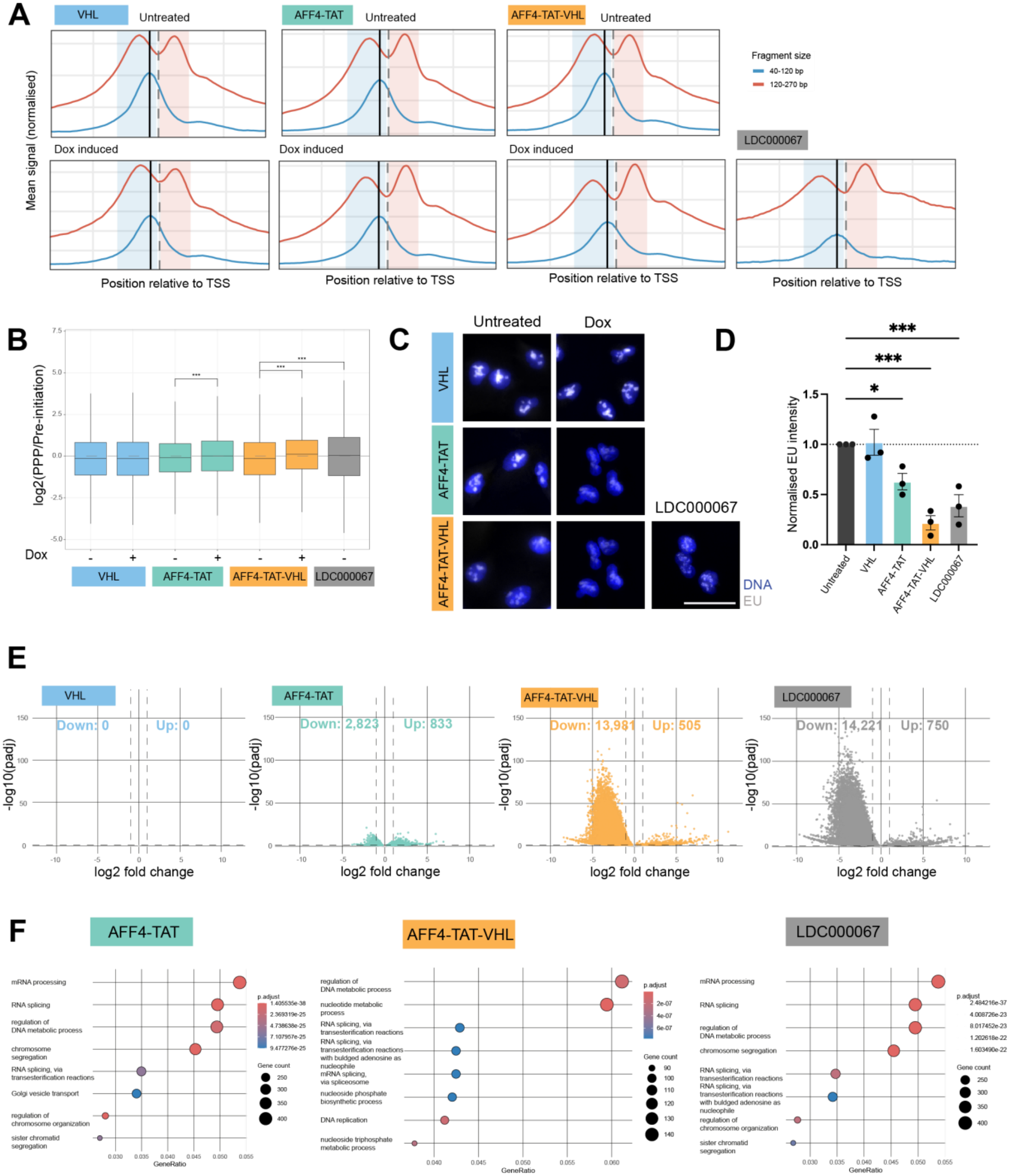
AFF4-TAT-VHL-mediated cyclin T1 degradation reduces global transcription. **A.** RNA Pol II levels across 40-120 bp (blue line) and 120-270 bp (red line) fragment lengths across all genes for each treatment condition. The TSS is defined by the 40-120 bp fragment peak. The pre-initiation peak is classified as -250 bp to +50 bp relative to the TSS (shaded blue) and the PPP peak is defined as +75 bp to +300 bp relative to the TSS (shaded red). **B.** Comparison of the ratio of the pre-initiation peak to the PPP peak across treatment conditions. A Wilcoxon rank-sum test was performed across the initiation: proximal-pause peak ratios for each condition, excluding genes with no signal. Benjamini-Hochberg corrected p values were then calculated. Significance values: compared with respective untreated controls, VHL Dox-induced = 0.76482; AFF4-TAT Dox-induced = 5.95E-07; AFF4-TAT-VHL Dox-induced = 4.76E-31; LDC000067 = 7.65E-10. Two independent biological replicates were performed. **C.** Representative images of EU incorporation assay in A549 VHL, AFF4-TAT and AFF4-TAT-VHL cells with or without 16 hours of Dox treatment compared with LDC000067 (20 μM), a CDK9 inhibitor. Scale bar is 50 µm. **D.** Quantification of EU incorporation assay a. shown as the average intensity of EU-positive signal within nuclei. Error bars indicate mean ± SEM of n = 3 independent biological repeats. One-way ANOVA test indicates significant differences between each treatment (Dox or LDC000067) and the untreated controls. Significance values: compared with respective untreated controls, VHL Dox-induced = 0.9998, AFF4-TAT Dox-induced = 0.0329; AFF4-TAT-VHL Dox-induced = 0.0001; LDC000067 = 0.0010. **E.** Volcano plots showing differential expression between VHL, AFF4-TAT and AFF4-TAT-VHL Dox-activated cells, and LDC000067 treated cells, with their untreated counterparts after 24 hours (n=4). **F.** GO term analysis of differentially expressed genes for AFF4-TAT-VHL and AFF4-TAT Dox-activated cells, and LDC000067 treated cells. No differential expression and therefore GO term enrichment was observed for the VHL line. Significance values: ns = P>0.05; * = P≤0.05; ** = P≤0.01; *** = P≤0.001; **** = P≤0.0001.

To directly assess the impact of the degrader and binder on nascent RNA synthesis, we performed an ethynyl uridine (EU) incorporation assay. LDC000067 was used as the positive control. The binder elicited a 40% reduction in nascent transcripts, whilst the degrader decreased transcription by 70%, surpassing the inhibitory effects of LDC000067 **(Figure 4C and D)**. Conversely, VHL alone exhibited no observable effect on transcription. To determine which genes are affected by this reduction in nascent transcription upon cyclin T1 degradation, RNA was harvested for sequencing 24 hours after doxycycline-induction of AFF4-TAT-VHL, AFF4-TAT and VHL, or LDC000067 treatment. AFF4-TAT-VHL (14486 genes) and LDC000067 (14971 genes) revealed a global reduction in transcription **(Figure 4E and Supplemental Figure 6E)**. A smaller decrease in transcription was observed after AFF4-TAT induction (3656 genes) and no changes resulted from VHL induction (0 genes; **Supplemental Figure 6F**). In turn, Gene Ontology term analysis showed that a wide range of processes were downregulated **(Figure 4F)**. Hallmark Gene Sets^49^ for MYC v1 and v2 targets, G2M Checkpoint, and Mitotic Spindle Formation were also downregulated **(Supplemental Figure 6G).** Our findings indicate that cyclin T1 degradation results in a global reduction in transcription due to a reduction in PPP release, leading to cell cycle arrest.

### Targeted cyclin T1 degradation leads to tumour regression *in vivo*

To evaluate the impact of cyclin T1 degradation on *in vivo* tumour dynamics, we established subcutaneous xenografts in athymic *NU(NCr)-Foxn1nu* mice. Adult mice were injected bilaterally in the flanks with 5x10^5^ A549 cells harbouring doxycycline-inducible expression systems for VHL, AFF4-TAT, or AFF4-TAT-VHL constructs. Tumour dimensions and body weights were monitored three times weekly following initial engraftment (**Figure 5A, Supplemental Figure 7A**). Mice were preassigned to receive either doxycycline-supplemented drinking water (2 g/L doxycycline, 3% sucrose) or vehicle control (3% sucrose) upon reaching an average tumour volume of 130 mm^3^. Two parallel cohorts were evaluated: a group harvested at 72 hours post-induction for tissue collection and a longitudinal group tracked over 10 days. Histological staining confirmed constitutive GFP expression across all harvested untreated tumours at both time points. Notably, activation of the AFF4-TAT-VHL bioPROTAC induced rapid tumour regression, driving tumour volumes back to baseline levels within 10 days (**Figure 5A and B)**. In contrast, the AFF4-TAT control yielded a modest reduction in tumour growth that plateaued over time, whereas the VHL control had no discernible effect on tumour progression. Inducible expression of the constructs upon doxycycline administration was verified via HA staining (**Figure 5C and 5D, Supplemental Figure 7B**). Quantitative analysis demonstrated a significant decrease in GFP-positive area within the AFF4-TAT-VHL doxycycline-treated group compared to both control cohorts at day 10 **(Figure 5D**), but not at day 3 (**Supplemental Figure 7B**). *In vivo* EdU incorporation analysis further revealed a reduction in proliferating GFP-positive cells in the AFF4-TAT group for the long-term study. A decrease in EdU-postivity in eGFP-positive cells was also observed in the AFF4-TAT-VHL group at day 3 in the short-term study (**Supplemental Figure 7B**). However, in the long-term AFF4-TAT-VHL group, the absence of a discernible GFP-positive cell population precluded direct assessment of EdU incorporation and proliferative activity within these cells. Taken together, these *in vivo* findings recapitulate the acute cytotoxicity observed *in vitro* and demonstrate that targeted cyclin T1 degradation serves as a potent strategy for driving rapid tumour regression.

**Figure 5.**
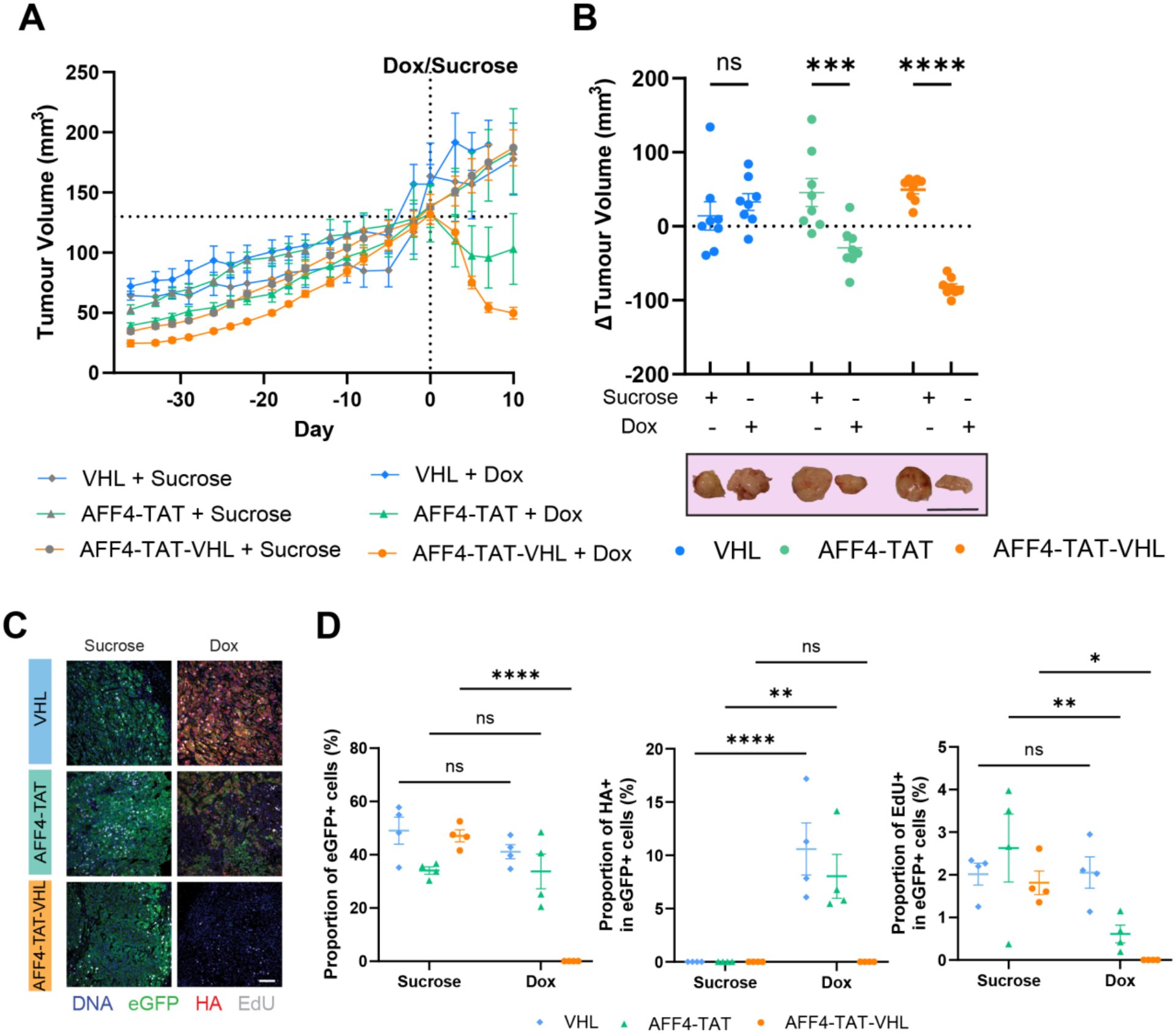
AFF4-TAT-VHL-mediated cyclin T1 degradation leads to rapid tumour regression. **A.** Tumour growth kinetics of A549 xenograft tumour in VHL (blue), AFF4-TAT (green), and AFF4-TAT-VHL (orange) with treatment of Dox or sucrose for 10 days. **B.** The changes in tumour size after 10-day administration of Dox or sucrose water in VHL, AFF4-TAT and AFF4-TAT-VHL groups. Data are represented by 4 mice (8 tumours) for each group and are presented as mean ± SEM. Šídák’s multiple-comparisons test indicates significant differences between Dox and sucrose treatment. Significance values: compared with sucrose treated, VHL Dox-induced = 0.6746; AFF4-TAT Dox-induced = 0.0006; AFF4-TAT-VHL Dox-induced<0.0001. Representative images of tumours at day 10; the scale bar is 1 cm. **C.** Representative immunofluorescent staining of A549 xenograft tumour 10-day post-Dox or sucrose treatment; the scale bar is 100 µm. Nuclei were labelled with Hoechst (blue), constitutive reporter expression is indicated by GFP (green). Dox-inducible expression of VHL, AFF4-TAT and AFF4-TAT-VHL was detected via HA immunostaining (red). Cell proliferation was evaluated by EdU incorporation (grey). **D.** Quantification of GFP-positive cells and the percentages of HA-positive and EdU-positivity in GFP-positive cells after 10-day administration of Dox or sucrose water in VHL, AFF4-TAT and AFF4-TAT-VHL groups. Data are represented by 4 mice (8 tumours) for each group and are presented as mean ± SEM. Šídák’s multiple-comparisons test indicates significant differences between Dox treated and untreated controls. Significance values: compared with respective untreated controls in GFP-positive proportions, VHL Dox-induced = 0.3803, AFF4-TAT Dox-induced = 0.9999; AFF4-TAT-VHL Dox-induced<0.0001; for HA-positivity in GFP-positive cells: VHL Dox-induced<0.0001, AFF4-TAT Dox-induced = 0.0012; AFF4-TAT-VHL Dox-induced>0.9999; for EdU-positivity in GFP-positive cells: VHL Dox-induced = 0.9999, AFF4-TAT Dox-induced = 0.0066; AFF4-TAT-VHL Dox-induced = 0.0146. Significance values: ns = P>0.05; * = P≤0.05; ** = P≤0.01; *** = P≤0.001; **** = P≤0.0001.

## Discussion

The therapeutic potential of targeting the P-TEFb complex has long been recognised, yet clinical progress has been hampered by the challenges of achieving sufficient selectivity with small-molecule kinase inhibitors^11,32^. In this study, we describe the rational design and implementation of bioPROTACs that offer a highly selective approach to disrupting P-TEFb through the targeted degradation of its regulatory subunit, cyclin T1. Our design strategy leveraged the unique cooperative binding of the SEC component AFF4 and the HIV protein TAT to cyclin T1. Structural analysis revealed that AFF4 and TAT bind to distinct but contiguous surfaces of cyclin T1^39,40,50^, which enabled us to engineer a novel dual AFF4-TAT recruitment domain. We demonstrated that whereas individual AFF4 or TAT peptides linked to E3 ligases were insufficient to drive robust degradation, their combination within a single polypeptide successfully recruited cyclin T1 to various E3 ligases, including VHL and SPOP, for proteasomal destruction. Interestingly, expression of the AFF4-TAT binder alone appeared to stabilise cyclin T1 protein levels, confirming that the observed depletion is driven specifically by the fused chimeric E3 ligase rather than endogenous machinery triggered by binder occupancy. A critical observation from our study is the functional divergence between cyclin T1 inhibition and depletion. The AFF4-TAT binder-only control, which occupies the recruitment site without inducing degradation, resulted in reduced cell proliferation and reduced promoter-proximal pause release but failed to trigger the robust apoptotic response observed with the full AFF4-TAT-VHL bioPROTAC. These data suggest that physical depletion of cyclin T1 exerts additional cellular stresses beyond simple transcriptional inhibition. These effects may stem from the concurrent destabilisation of other P-TEFb-associated proteins, or the induction of an RNA Pol II degradation-dependent apoptotic response^51^. Consequently, cyclin T1-targeting bioPROTACs serve as powerful molecular tools to dissect the differential consequences of target inhibition versus complete protein removal.

Furthermore, our approach provides a significant mechanistic advantage over existing CDK9-targeted therapies. In contrast to reported CDK9 PROTACs, which largely degrade the kinase without significantly affecting cyclin T1 levels^11^, we found that AFF4-TAT-VHL induced the concomitant degradation of the catalytic partner CDK9, which may be directly or indirectly. Thus, by targeting the regulatory cyclin, we achieve a potent depletion of the entire P-TEFb complex. The strategy of targeting cyclin T1 may overcome the dose-limiting toxicities and lack of specificity that have historically plagued CDK9 inhibitors, particularly because cyclin T1 is naturally downregulated in mature somatic tissues but upregulated in many cancers^29,52,53^.

In a NSCLC model, AFF4-TAT-VHL bioPROTAC treatment induced robust cell cycle arrest at multiple checkpoints, impaired colony formation, and triggered significant apoptosis, highlighting the therapeutic potential of this approach in solid tumours. While bioPROTACs present a potent modular platform for target depletion^22^, their transition to the clinic necessitates overcoming challenges associated with the delivery of large biological molecules. Historically, the delivery of proteins has been limited to small cell-penetrating peptides (typically <40 amino acids)^54^. However, the landscape of TPD is rapidly evolving, with a growing number of companies paving the way for heterobifunctional molecules in clinical trials. Addressing the delivery hurdle, we have demonstrated the utility of modRNA as a versatile vehicle for bioPROTAC expression. Our data in HiBiT-cyclin T1 HEK 293 cell lines show that modRNA-mediated delivery of AFF4-TAT-VHL results in a sustained loss of cyclin T1 protein levels. This persistent degradation profile suggests that modRNA delivery could circumvent the need for constant re-administration and provides a viable path toward therapeutic application^55^. Alternatively, delivery as a transgene via adeno-associated virus (AAV) vectors could also be utilised^56^. These advancements signify a clear trajectory toward developing P-TEFb-targeted degraders with favourable pharmacokinetic profiles.

More broadly, targeting the regulatory cyclin subunit rather than the highly conserved ATP-binding pocket of the catalytic kinase represents a potential alternative in CDK-directed drug discovery. Cyclins govern the substrate specificity, subcellular localisation, and biological activity of their partner CDKs, yet the vast majority of current therapeutics target the homologous kinase active site. By contrast, cyclin subunits contain unique primary sequences and structurally distinct protein-interaction surfaces that can be exploited to achieve exquisite subunit, isoform, and complex specificity^5^, as exemplified here by the selective depletion of cyclin T1 without affecting its paralogue cyclin T2. Extending this paradigm beyond P-TEFb offers compelling mechanistic advantages across the wider CDK–cyclin family. We selected cyclin T1 as an exemplar given its central role in transcriptional regulation and strong biological validation in cancer, but this strategy holds broad applicability across both transcriptional and cell-cycle complexes in diverse disease settings. Discovering selective small-molecule warheads, such as PROTACs or molecular glues against non-enzymatic cyclin surfaces remains chemically challenging and resource-intensive. Deploying bioPROTACs as a modular, genetically encodable screening platform provides an efficient first-line strategy to interrogate the functional consequences of acute cyclin depletion across disease models. By harnessing natural partner peptides, nanobodies, or rationally designed peptides, cyclin-targeted bioPROTACs can rapidly establish proof-of-concept efficacy, uncover complex-specific vulnerabilities, and prioritise the highest-value cyclin targets before committing to small-molecule degrader discovery or advancing directly toward biologic therapeutics.

## Methods

### Construction of doxycycline-inducible eGFP and cyclin T1-eGFP HEK 293 cell lines

eGFP and cyclin T1-eGFP were cloned into pcDNA5 FRT TO via restriction digestion at the HindIII and XhoI sites. These plasmids were transfected into Flp-In^TM^ 293 T-REx cells via electroporation, alongside POG44, a plasmid which contains a flippase that allows recombination of the gene of interest (GOI) and hygromycin resistance into the FRT site. This removed the gene conferring zeocin resistance previously present at the FRT site. The GOI is under the control of a tetracycline (Tet) repressor, so is only expressed when the cell line is treated with doxycycline. Stable cell line selection was performed with 100 μg/mL hygromycin. To ensure only cells expressing the eGFP constructs were present, cell cultures were treated with 100 ng/mL doxycycline and then FACS was performed for eGFP positivity using a BD FACSAria^TM^ III (BD Biosciences).

### Construction of HiBiT-cyclin T1 and LgBiT constitutive HEK 293 cell line

HiBiT-cyclin T1 was cloned into pcDNA3.1+ by Gibson assembly and transfected into HEK 293 cells constitutively expressing LgBiT (Promega). After 24 hours of transfection, treatment with 750 µg/mL geneticin was initiated. Media, containing this antibiotic, was replaced every 3 days until single cell-derived colonies developed. Individual colonies were then propagated and construct integration validated using the Nano-Glo® HiBiT Lytic Detection System (N3030, Promega).

### bioPROTAC construction

Chimeric E3s, containing a GFP-targeting nanobody with a 3xHA tag at the N-terminus and under a doxycycline-inducible promoter, were constructed in pcDNA5 FRT/TO. Gene fragments encoding other degraders were ordered as gBlocks (IDT) and cloned into the plasmid pcDNA5 FRT/TO using NEBuilder^®^ HiFi DNA Assembly Master Mix (NEB) according to the manufacturer’s instructions. These degraders also have 3xHA N-terminal tag and are expressed under a doxycycline-inducible promoter. All screened degraders have a C-terminal mCherry preceded by a T2A self-cleaving peptide sequence.

### Flow cytometry assay of degradation of cyclin T1-eGFP and endogenous cyclinT1

Cells were either seeded in 24-well plates at a density of 3 × 10⁵ cells per well or in 12-well plates at a density of 7.5 × 10⁵ cells per well, in DMEM containing 10% FBS (complete media), without antibiotics. The following morning, transfection of bioPROTACs was performed using Mirus TransIT-2020, as per manufacturer’s protocol. 24 hours post-transfection, doxycycline was added at a concentration of 100 ng/mL. Degradation of cyclin T1-eGFP was analysed 48 hours after transfection. Cells were washed with PBS, trypsinised, and resuspended in FACS buffer (PBS with 2% FBS), with 1 μg/mL DAPI. Data was then acquired using an Attune NxT flow cytometer (Thermo Fisher Scientific). All analysis was performed using FlowJo (10.10.0) software. Events were gated to include live single cells and analysis performed on mCherry positive events. The geometric mean/MFI (Median Fluorescence Intensity) of GFP was calculated for each dataset. Data are from at least 3 independent experiments and displayed as the MFI + standard error of the mean. To test for degradation of endogenous cyclin T1, HEK 293 cells were transfected with candidate bioPROTACs and their expression induced, as described above. 48 hours after transfection, wells were washed, trypsinised and suspended in 1 mL PBS. After a further wash with PBS, cells were stained with eBioscience™ Fixable Viability Dye eFluor™ 450 (Thermo Fisher Scientific) for 30 minutes at RT, diluted 1:1000 in PBS. Fixation, permeabilisation and staining was performed using the eBioscience™ Foxp3/Transcription Factor Staining Buffer Set (Thermo Fisher Scientific) according to manufacturer’s protocol. Antibody labelling was performed using Alexa 647-labelled anti-cyclin T1 antibody (ab225325, Abcam), diluted 1:100 in wash buffer (PBS + 2% FBS). Events were gated to include live single cells and analysis performed on mCherry positive events using FlowJo (10.10.0) software. The geometric mean (Median Fluorescence Intensity) of Alexa Fluor® 647 was calculated for each dataset. Data are from at least 3 independent experiments and displayed as the MFI + SEM. Data analysis was performed using GraphPad Prism V10, using a one-way ANOVA to assess the presence of a treatment effect and Dunnett’s multiple comparison test to compare between specific conditions.

### Live-cell microscopy

Cyclin T1-eGFP and eGFP stable cell lines were seeded in μ-Slide 8-well plates (Cat. #80826, ibidi) and transfected as described above. Prior to imaging, transfection media was aspirated and replaced with Leibovitz L-15 Medium (Cat. #11570396, Gibco^TM^). Imaging was performed using an IX83 Inverted Microscope (Olympus). During live cell imaging, cell cultures were maintained within a humidified chamber at 37°C. Images were taken at 5-7 focal planes per well. Images were prepared using FiJi. Analysis of fluorescence intensity was performed using CellProfiler.

### Immunoprecipitation

Cell cultures were grown in 100 mm cell-culture dishes. Samples were taken at each stage for western blot analysis. Prior to harvesting, dishes were washed with 10 mL ice-cold PBS. 1 mL chilled immunoprecipitation buffer (50 mM Tris-HCl pH 7.5, 150 mM NaCl, 3 mM magnesium chloride, 10% (v/v) glycerol, 0.1% (v/v) Nonidet P-40 and SigmaFast^TM^ Protease Inhibitor Cocktail (S8830, Sigma Aldrich)) was added. Cells were scrapped into 1.5 mL eppendorf tubes and processed 5 times with a homogeniser (15595809, Fisherbrand^TM^) on power setting 5 for 5 seconds followed by 5 seconds on ice. Homogenate was then clarified by centrifugation at 750 x g for 5 minutes at 4 °C. Anti-HA-agarose (A2095-1ML, Merck) was mixed 1:1 with immunoprecipitation buffer. 50 μL of the resultant mixture was incubated with 500 μL of clarified homogenate on a roller at 4 °C for 2 hours. The mixture was centrifuged as previously and unbound supernatant collected. The anti-HA-agarose was resuspended in a further 500 μL immunoprecipitation buffer, centrifuged as described and supernatant collected. Washes were repeated 3 times. Finally, anti-HA-agarose with bound protein was suspended in SDS-PAGE buffer for western blot analysis.

### SDS-PAGE and western blot

Cell cultures to be harvested were washed and lysed according to standard procedures for western blotting. Lysates were diluted 1:3 with loading dye (100 mM Tris-HCl pH 6.8, 4% (w/v) SDS, 0.2% Bromphenol Blue, 20% (v/v) glycerol, 5% β-mecaptoethanol). Gel electrophoresis was performed using polyacrylamide gels, with an acrylamide concentration appropriate for the mass of the proteins being investigated. Electrophoresis was typically performed for 15 minutes at 80 V followed by 45 minutes at 180 V in running buffer (0.25M Tris-HCl, 1.92 M glycine, 1% (w/v) SDS).

All protein transfers were performed via semi-dry electroblotting onto PVDF membranes (Immobilin-P, Merck) using a Pierce Power Blot Cassette (Thermo Fisher Scientific). Transfers were typically performed with a voltage of 15 V and a current of 2.5 A for 30 minutes. Membranes were cut, as required, to allow separate staining of proteins of different masses and blocked for 1 hour in 5% (w/v) skimmed milk (Marvel) at room temperature with gentle agitation. Primary antibody incubations were typically performed overnight at 4 °C in 5% milk. Subsequently, stained membranes were washed three times for 5 minutes with PBS-T (PBS, 0.1% Tween 20). HRP-conjugated secondary antibody stains were performed according to primary antibody species at a dilution of 1:10,000. The following primary antibodies were used: α-Tubulin (HRP-66031, ProteinTech; 1:1000); β-actin (60008-1, ProteinTech; 1:1000); CDK9 (2316, Cell Signalling Technology; 1:1000); cyclin T1 (81464, Cell Signalling Technology; 1:1000); cyclin T2 (21860-1-AP, ProteinTech; 1:1000); Elongin B (10779-1-AP, ProteinTech; 1:1000); GFP (A21311, Thermo Fisher Scientific; 1:10000); HA (3724, Cell Signalling Technology; 1:1000); Phospho-Rbp1 CTD (S2) (13499, Cell Signalling Technology; 1:1000); Rbp1 CTD (2629, Cell Signalling Technology; 1:1000); vinculin (13901, Cell Signalling Technology; 1:1000); cMYC (ab37072, abcam; 1:1000). The following secondary antibodies were used: polyclonal swine anti-rabbit immunoglobulins/HRP (P0399, Agilent) and polyclonal rabbit anti-mouse immunoglobulins/HRP (P0260, Agilent). PBS-T washes were repeated as above before imaging. All HRP-stained membranes were developed using Amersham ECL Western Blotting Detection Reagent (Cytiva). Detection of chemiluminescence was performed using an Odyssey Fc Imaging System (LI-COR).

### Lentiviral production and transduction

VHL, AFF4-TAT and AFF4-TAT-VHL were inserted into SIN40C.TRE.MCS.IRES.dTomato.PGK.sfGFP.P2a.Tet3G (169283, Addgene), provided as a gift from Dirk Heckl, in the Tet-operator mediated region via Gibson assembly. Lentiviral particles were generated using HEK 293FT cells seeded at 3-5 × 10⁶ cells per 10 cm dish (or equivalent in T75 flasks). The following day, cells were transfected with a DNA mixture containing the transfer plasmid (8 μg), psPAX2 (4 μg), and pMD2.G (4 μg), using polyethylenimine (PEI) at a DNA:PEI ratio of 1:2.5 (w/w). DNA and PEI were each diluted in serum-free DMEM, combined, incubated for 10-20 minutes at room temperature, and added dropwise to cells in fresh complete medium. At 48 hours post-transfection, viral supernatants were harvested, filtered through a 0.45 μm membrane, and supplemented with polybrene (8 μg/mL) for immediate use or stored at −80 °C. Destination cells (A549) were seeded the previous day and infected with the lentiviral supernatant for 48-72 hours. Following infection, cells were washed with PBS, cultured in fresh complete medium, and subjected to fluorescence-activated cell sorting using a BD FACSDiscover™ S8 enabling single-cell resolution for downstream validation. Single-cell colonies were expanded and cryopreserved.

### Doxycycline-induction time course

A549 cell lines doxycycline-inducible for expression of VHL, AFF4-TAT or AFF4-TAT-VHL constructs were seeded in 6-well plates at a density of 3 × 10⁵ cells per well. Construct expression was induced by addition of doxycycline at a final concentration of 0.2 µg/mL. Cells were harvested after 16, 24, 48 and 72 hours in the presence or absence of doxycycline. At each time point, cells were washed with PBS, trypsinised and collected by centrifugation at 300 × g for 5 min. The supernatant was discarded, and cell pellets were processed for protein extraction and immunoblotting.

### Carfilzomib rescue

A549 cells expressing the doxycycline-inducible AFF4-TAT-VHL construct were seeded in 12-well plates at a density of 2 × 10⁵ cells per well one day before treatment. Cells in the carfilzomib (CFZ) treatment group were pretreated with 20 µM CFZ for 30 min before addition of doxycycline (0.2 µg/mL). Cells treated with doxycycline alone were included as controls. Cells from both treatment groups were harvested at 1, 2, 4, 6 and 8 hours after doxycycline addition. A separate well, receiving neither doxycycline nor CFZ, was harvested after 8 hours as an untreated control. Cell samples were processed for protein extraction and immunoblotting.

### Proliferation assay

Proliferation of A549 stable cell lines wasevaluated using the Click-iT® Plus EdU 647 Alexa Fluor® Imaging Kit (C10640, Thermo Fisher Scientific), following the manufacturer’s protocol. Cells were seeded in 12-well plates at a density of 5 × 10^5^ cells per well and treated with or without doxycycline (0.2 µg/mL) for 16 hours. Where indicated, cells were co-treated with a CDK9 inhibitor, LDC000067 (20 µM). EdU (10 µM) was added for the final 2 hours of incubation. Cells were fixed in 3.7% formaldehyde for 15 minutes at room temperature, quenched with 50 mM NH₄Cl for 15 minutes, and washed in 3% BSA in PBS, followed by permeabilisation with 0.5% Triton® X-100 in PBS for 20 minutes. Incorporated EdU was labelled by copper-catalysed click chemistry using Alexa Fluor® 647 picolyl azide, and nuclei were counterstained with Hoechst (33342, Thermo Fisher Scientific). Coverslips were mounted in ProLong™ Gold Antifade Mountant (P36934, Thermo Fisher Scientific). Fluorescence imaging was performed using a Leica DM6 microscope. Quantification of total nuclei and EdU-positive cells was performed using CellProfiler. Mitotic index was assessed by immunofluorescent detection of phospho-histone H3 (Ser10). A549 stable cell lines were treated with or without doxycycline (0.2 μg/mL) for 16 hours. Cells were fixed in 3.7% formaldehyde for 15 minutes at room temperature, quenched using 50 mM NHCl_4_ and blocked with 5% normal goat serum in PBS (blocking buffer) with 0.3% Triton X-100 for 1 hour. Samples were incubated overnight at 4 °C with mouse monoclonal anti-phospho-histone H3 (Ser10) antibody (9706, Cell Signalling Technology; 1:400). After three times of PBS washing, cells were incubated with Goat anti-Mouse IgG (H+L) Cross-Adsorbed Secondary Antibody, Alexa Fluor® 647 (A-21235, Thermo Fisher Scientific; 1:400) for 2 hours at room temperature in the dark, followed by nuclear counterstaining with Hoechst (B2883, Sigma). Fluorescence images were acquired using Leica DM6, and phospho-histone-H3-positive signals were quantified using CellProfiler.

### Cell colony formation assay

A549 stable cell lines were seeded in 6-well plates at a density of 500 cells per well in RPMI-1640 medium supplemented with 10% tet-free FBS. Cells were cultured under standard conditions in the presence or absence of doxycycline (0.2 μg/mL). Medium was refreshed every 3 days. Colonies were allowed to grow until reaching approximately 50 cells per colony, at which point they were fixed with 3.7% paraformaldehyde for 15 minutes and stained with 0.5% crystal violet. Plates were washed, airdried, imaged, and colony formation was quantified using ImageJ analysis software.

### Immunofluorescence detection of apoptosis

Apoptosis was evaluated in A549 stable cell lines by immunofluorescent detection of cleaved caspase-3 (Asp175). Cells were seeded on coverslips and cultured for 16 hours and 72 hours with or without doxycycline (0.2 µg/mL); doxorubicin (2 µM) was included as a positive control. Following treatment, cells were fixed, quenched, and blocked as described for the proliferation assay. Samples were incubated overnight at 4 °C with a rabbit monoclonal anti-cleaved caspase-3 (Asp175) antibody (9661, Cell Signalling Technology; 1:400 dilution in blocking buffer). After three washes with PBS, cells were incubated for 2 hours at room temperature with Alexa Fluor® 647-conjugated goat anti-rabbit IgG secondary antibody (A-21244, Thermo Fisher Scientific; 1:400). Nuclei were counterstained with Hoechst (B2883, Sigma; 1:6000), and coverslips were mounted using ProLong™ Gold Antifade Mountant (P36934, Thermo Fisher Scientific). Images were acquired using a Leica DM6 microscope and quantified using CellProfiler.

### Flow cytometry detection of cell cycle arrest

A549 stable cell lines were harvested and washed with PBS + 2% FBS, then pelleted by centrifugation at 500 × g for 5 minutes. Cells were fixed in 4% methanol-free formaldehyde (J60401.AP, Thermo Fisher Scientific) on ice until all samples were collected, then washed twice in PBS + 2% FBS. Fixed cells were stained with 1 µg/mL DAPI (5748, BIO-TECHNE) diluted in PBS containing 0.1% Triton® X-100 for 30 minutes at room temperature in the dark and subjected to flow cytometry acquisition on Attune Nxt (Thermo Fisher Scientific) and data analysis with FlowJo (10.10.0).

For rescue experiments, cell cycle profiles were compared across increasing doses of cyclin T1 modRNA in doxycycline-induced and non-induced conditions to assess the extent of phenotypic recovery. A549 AFF4-TAT-VHL cells were pre-treated with or without doxycycline for 6 hours to induce protein expression, followed by cyclin T1 modRNA transfection. Cells were harvested 24 hours after doxycycline induction for downstream analysis.

### Molecular cloning and in vitro transcription of modified mRNA

DNA sequences encoding VHL, AFF4-TAT, and AFF4-TAT-VHL were cloned into a pBluescript (pBS) backbone containing 5′ and 3′ untranslated regions (UTRs) by restriction enzyme-mediated double digestion and ligation. The ligation products were transformed into NEB 5-alpha High Efficiency Competent Escherichia coli (C2988J, NEB), followed by colony selection and plasmid isolation. The integrity of the resulting plasmids was verified by whole-plasmid sequencing (Plasmidsaurus). Sequence-verified plasmids were subsequently used as templates for PCR amplification using Platinum High Fidelity DNA Polymerase (11304011, Thermo Fisher Scientific) to introduce an 80-nucleotide poly(A) tail. Modified mRNAs (modRNAs) were synthesised from the amplified DNA templates by in vitro transcription (IVT) using the HiScribe T7 High Yield RNA Synthesis Kit (E2040S, NEB), with N1-methylpseudouridine-5′-triphosphate (m1ΨTP) (N0431S, NEB) substituted for uridine triphosphate (UTP). Co-transcriptional capping was performed using CleanCap AG (040N-7113-10, TriLink BioTechnologies). Following transcription, residual DNA templates were removed by DNase I (R0176S, NEB) digestion, and the resulting modRNAs were purified using the Monarch RNA Cleanup Kit (T2050L, NEB). Purified modRNAs were measured using NanoDrop™ One/OneC Microvolume UV-Vis Spectrophotometer (Thermo Fisher Scientific) and stored at −80 °C until further use. ModRNAs were verified by *in vitro* rabbit reticulocyte lysates (L4960, Promega) according to the manufacturer’s instructions. Purified modRNA was incubated with rabbit reticulocyte lysate at 30 °C for 90 min. Translation products were subsequently analysed by western blot to confirm the expression of the encoded protein. Reactions without modRNA served as negative controls.

### Live-cell luminescence assay for modRNA translation

For live-cell measurements of degradation, HEK 293 cells stably expressing HiBiT-cyclin T1 and LgBiT were forward-transfected with 0.625 pmol of modRNA using Lipofectamine RNAiMAX (13778150, Thermo Fisher Scientific) according to the manufacturer’s instructions. Cells were seeded at 2 × 10^4^ cells per well in white-walled, clear-bottom 96-well plates (655098, Greiner Bio-One CELLSTAR) in phenol red-free Leibovitz’s L-15 medium supplemented with 10% FBS. Nano-Glo Endurazine substrate (N2570, Promega; 1:200) was added 2 hours prior to measurement. Plates were then transferred to a CLARIOstar Plus plate reader (BMG Labtech) maintained at 37 °C, 5% CO_2_, and luminescence was recorded at 12-min intervals for 72 hours (470 +/- 80 nm). HEK 293 LgBiT cells were included as a negative control. Luminescence data were normalised at each time point to mock-transfected controls (no modRNA).

### CUT&RUN

DNA was extracted using CUTANA™ ChIC/CUT&RUN Kit (#86652, EpiCypher) following the manufacturer’s protocol. IgG-only controls for both rabbit (#13-0042, EpiCypher) and mouse (#68860, Cell Signalling Technology) antibodies were performed to establish background DNA enrichment. PCR amplification and 150-base pair double-ended Illumina sequencing was performed by GENEWIZ at Azenta Life Sciences. CUT&RUN sequencing reads were processed using the nf-core/cutandrun pipeline (v3.2.2). Alignment to the annotated human reference genome (GRCh38/hg38, GENCODE v49 annotation). PCR duplicates were removed using Picard MarkDuplicates (v3.1.0).

CUT&RUN using a cyclin T1 antibody (#81464, Cell Signalling Technology) was performed on untreated A549 cells to generate a cyclin T1-associated and transcriptionally active gene list. Peaks were identified using MACS3 (v3.0.4) with default settings and peaks within ±1kb of an annotated TSS were progressed. CUT&RUN using an antibody targeting total RNA Pol II (#05-623, Merck) was used for analysis of pre-initiation and proximal-pause peaks. Separate bigWig files were generated for four different fragment-sizes: 40-120 bp, 120-270 bp, 270-440 bp and 440-620 bp utilising deepTools^57^. Signal matrices were then calculated for ±500 bp of annotated TSSs within the cyclin T1-associated gene list.

Pre-initiation and proximal-pause peaks are observed primarily in 120-270 bp fragments, whilst an initiation peak, consisting of 40-120 bp fragments is observed adjacent to the TSS. Analysis was based upon methods previously published^46^. To ensure only genes undergoing transcription initiation were analysed, initiation peaks positions were identified per gene by fitting a loess curve (span=0.05) to the averaged negative control 40-120 bp signal profile. Signal that was not within ±500 bp of the annotated TSS or lower than a threshold signal of the mean +2 standards deviations was excluded from analysis. The pre-initiation and promoter-proximal peak positions were defined as -250 bp to +50 bp of the TSS and +75 bp to +300 bp of the TSS respectively. Regions were selected to maximise capture of these peaks whilst excluding overlap. Statistical analysis was performed between untreated and treated conditions using Wilcoxon rank-sum tests with Benjamini-Hochberg multiple testing corrections.

### RNA-sequencing

RNA was submitted to Plasmidsaurus suspended in Zymo DNA/RNA Shield (R1100-50, Zymo Research) for library preparation and 3’-end count sequencing using Illumina NovaSeq instruments. FastQ generation and demux was performed using BCL Convert v4.3.6 and fqtk v0.3.1. Reads were then filtered using FastP v0.24.0, including poly-X and 3’ quality-based tail trimming. Reads were aligned (STAR v2.7) and counted (Subread v2.1.1) using reference genome GRCh38.114 and delivered as deduplicated (UMICollapse v1.1.0) and coordinate-sorted (samtools v1.21) BAM files. Condition-dependent variation in RNA yield was expected, due to different transcriptional rates during treatment conditions. Therefore, mitochondrial gene expression, which is controlled independently to RNA Pol II, was used to calculate normalisation factors.

Normalised read counts were then analysed. Principal component and differential expression analysis was performed using DESeq2^58^ and plots generated with ggplot2. Volcano plots were generated for relevant genesets from the MSigDB Hallmark collections^49^. For each comparison, changes relative to background were assessed using a Wilcoxon rank-sum test which compares fold change distribution against that of all other tested genes. Gene Ontology (GO) term analysis was performed for biological process enrichment on significantly downregulated genes using the Bioconductor package clusterProfiler. Only genes with a mean normalised expression (baseMean) of above 50 were used for analysis, to exclude high fold-changes from lowly expressed genes.

### EU incorporation assay for nascent RNA synthesis

Nascent RNA synthesis in A549 stable cell lines (VHL, AFF4-TAT, and AFF4-TAT-VHL) was assessed using the Click-iT RNA Imaging kit (C10330, Thermo Fisher Scientific), with modifications to the manufacturer’s protocol. Cells were seeded and treated with or without doxycycline (0.2 µg/mL) for 16 h. Where indicated, cells were co-treated with the CDK9 inhibitor LDC000067 (20 µM). 5-Ethynyl uridine (EU; 1 mM) was added during the final 1 hour of incubation to label newly synthesised RNA. Cells were fixed with 3.7% formaldehyde in PBS for 15 min at room temperature, followed by quenching with 50 mM NH₄Cl for 15 min. Cells were subsequently washed with PBS and permeabilised with 0.5% Triton X-100 in PBS for 15 min. Following permeabilisation, cells were washed and incubated with freshly prepared Click-iT reaction cocktail containing Alexa Fluor® 647 azide (A10277, Thermo Fisher Scientific; 10 µM) for 30 min at room temperature, protected from light. Cells were subsequently washed with Click-iT reaction rinse buffer and PBS, both for 5 min, and nuclei were counterstained with Hoechst 33342 (1:1000 in PBS) for 15 min at room temperature. After washing twice with PBS, coverslips were mounted using ProLong Gold Antifade Mountant (P36934, Thermo Fisher Scientific). Fluorescence images were acquired using a Leica DM6 microscope and mean nuclear EU fluorescence intensity was quantified using CellProfiler and normalised to the untreated control.

### Ethical approval and Animal studies

Animal experiments received ethical approval and were conducted in accordance with Home Office UK guidelines, under project licence PP2595143 (Wilson), which was approved by the Animal Welfare and Ethical Review Body (AWERB) at the University of Cambridge. NU(NCr)-Foxn1nu mice were obtained from Charles River. To generate xenograft tumours, asynchronous growing cell lines were harvested and immediately before injection mixed 1:1 with Cultrex RGF BME (Biotechne). Subcutaneous injections of 5 × 10⁵ cells per flank were performed. Tumour size was assessed via calliper measurement. At the end of the experiment, animals were killed by Schedule 1 method and subcutaneous tumours, were collected and fixed in 10% neutral-buffered formalin overnight at room temperature, before moving tissues to 70% ethanol and processed into paraffin wax.

### Histology

Tissue samples were processed overnight using a HistoCore PEARL tissue processor (Leica Biosystems) through sequential dehydration in graded ethanol, clearing in xylene, and infiltration with molten paraffin wax at 65 °C. Samples were subsequently embedded in paraffin using a HistoCore embedding centre (Leica Biosystems). Paraffin-embedded tissues were sectioned at 4 µm using a Leica microtome, floated onto a warm water bath, and mounted onto glass slides. Sections were dried at 60 °C for 1 hour before staining. For immunofluorescence staining, tissue sections were deparaffinised in two changes of xylene and rehydrated through two changes of 100% ethanol, followed by 70% ethanol and Milli-Q water, with each step performed for 5 min. Heat-induced antigen retrieval was performed by boiling the sections in citrate-based Antigen Unmasking Solution (H-3300 Vector Laboratories; 1:100) for 10 min, followed by cooling by tap water. Prior to primary antibody incubation, incorporated EdU was fluorescently labelled using the Click-iT EdU Imaging Kit (C10640, Thermo Fisher Scientific) according to the manufacturer’s instructions for 30 min. Sections were washed and blocked in PBS containing 2.5% horse serum and 1% bovine serum albumin (BSA) for 20 min. Sections were subsequently incubated overnight at 4 °C with goat anti-GFP polyclonal antibody (ab5450, Abcam; 1:100) and rabbit anti-HA-tag monoclonal antibody (3724S, Cell Signalling Technology; 1:100) protected from light. Following washing in PBS, sections were incubated for 1 hour in the dark with Alexa Fluor® 488-conjugated donkey anti-goat IgG (A11055, Thermo Fisher Scientific) and Alexa Fluor® 555-conjugated donkey anti-rabbit IgG (A31572, Thermo Fisher Scientific; 1:200). Nuclei were counterstained with Hoechst (B2883, Sigma; 1:6000), and sections were mounted using ProLong Gold Antifade Mountant (P36934, Thermo Fisher Scientific). Fluorescence images were acquired using a Leica DM6 microscope.

We developed a custom image analysis script for Fiji^59^ to automatically apply a robust, high-throughput analysis pipeline to our image datasets. The script segments eGFP and HA-positive areas in each field and calculates the double positive overlap area. Fields containing no GFP are excluded using broad pre-set limits on overall intensity distribution moments to identify distributions with only background signal. Nuclei are segmented using Huang’s fuzzy entropy threshold^60^ applied to frequency bandpass filtered Hoechst signal. Nuclei are classified as GFP positive if they are contained in the GFP signal area, which is based on the values in that field only and therefore limits the effect of variation in GFP intensity between fields and samples. HA and EdU positive calls are made by comparing their intensity Z-score in the complete analysed dataset to values set by an expert cell biologist.

## Acknowledgements & Funding

LB was funded by a Wolfson College-David James PhD studentship. JWN was funded by Cambridge Trust and China Scholarship Council (CSC) PhD studentships. LSI and CHW acknowledge funding from a Rosetrees Trust continuation grant (CF-2024-M-2\108), Cambridge Enterprise Technology Investment fund (A31970), and BBSRC Engineering Biology Mission Award (BB/Y007816/1). We acknowledge support from University Biomedical Services and Department of Pathology flow cytometry and histology facilities.

## Competing interests

The authors declare no competing interests. A patent application describing the cyclin T1-targeting bioPROTAC design is currently pending.

## Data availability

Raw sequencing data generated in this study are available on Array Express under Accession numbers E-MTAB-17504 and E-MTAB-17976. Analysis script for histological analysis is available at https://github.com/gurdon-institute/tumour_measure.

## Author contributions

Conceptualisation (LSI, CHW, LB, JWN), Funding acquisition (CHW, LSI), Investigation (LSI, CHW, LB, JWN, PJER, CA, AR, AS), Software (AR, RB), Project administration (CHW, LSI), Writing – original draft preparation (LSI, CHW, LB, JWN), Writing – review and editing (LSI, CHW, LB, JWN, CA, PJER, AR).

## Notes

### Competing Interest Statement

The authors have declared no competing interest.

