## Supplemental data for "Rationally Designed Targeted Degraders of Cyclin T1 Constrain Transcription Elongation and Cause Tumour Cell Apoptosis"


Supplemental Figures 1 – 7

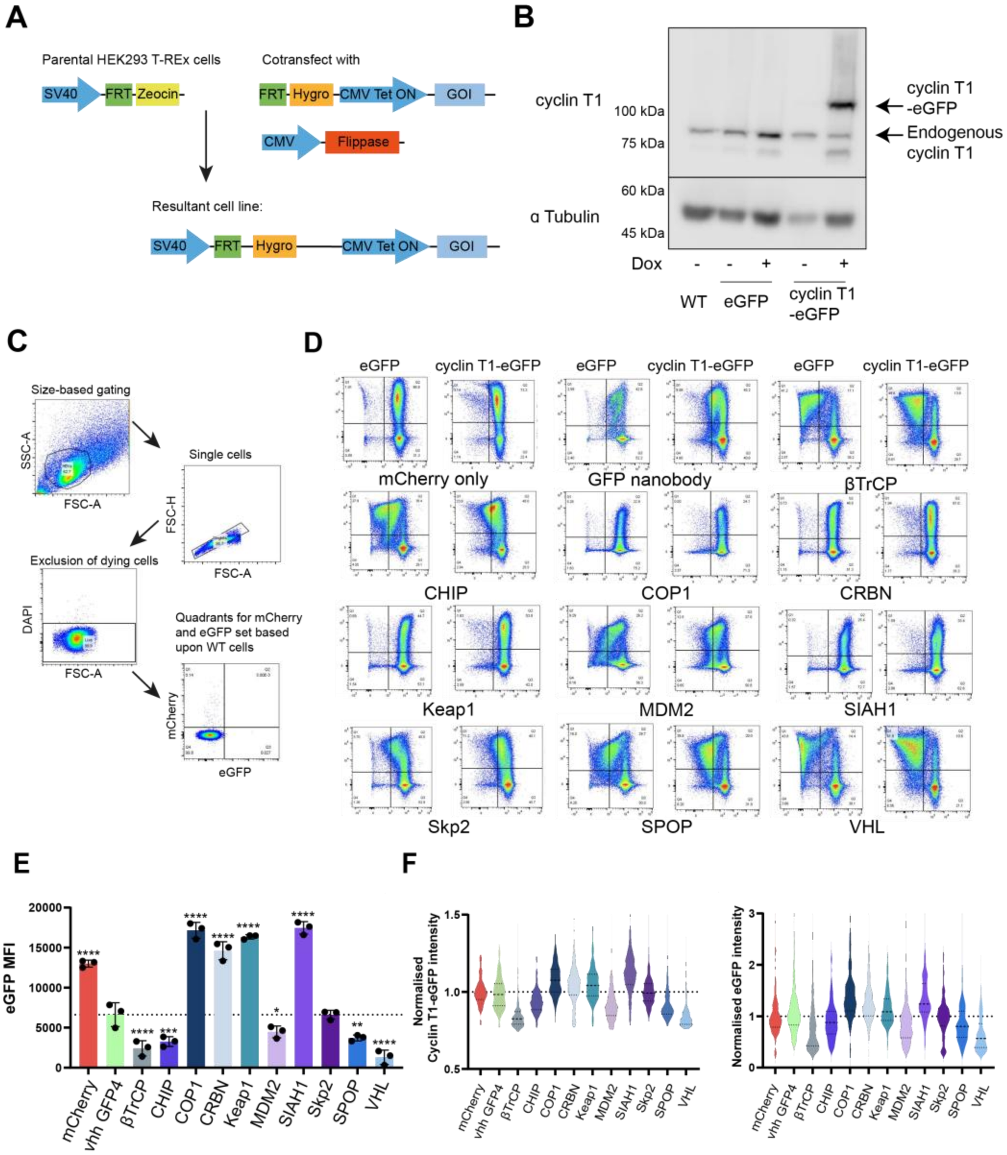


Supplementary Figure 1

**Supplemental Figure 1: Validation of cyclin T1-eGFP and eGFP doxycycline-inducible HEK 293 cell lines and screening of GFP nanobody-based bioPROTACs for degradation of cyclin T1-eGFP and eGFP**

**A.** Schematic showing development of cyclin T1-eGFP and eGFP doxycycline-inducible HEK 293 cell lines. Flp-In™ 293 T-Rex cells stably express FRT/zeocin (conferring zeocin resistance), and a Tet-repressor. These cells were transfected with pcDNA5 FRT TO, containing cyclin T1-eGFP or eGFP, alongside POG44. POG44 encodes a flippase which catalyses recombination of the GOI into the FRT site.

**B.** Western blot validation of doxycycline-inducable cyclin T1-eGFP HEK 293 cells.

**C.** Gating strategy for analysis of flow cytometry data from bioPROTAC-treated cyclin T1-eGFP cells. Analysis was performed on singlet, live (DAPI negative) cells and gated for mCherry positivity, indicating successful transfection.

**D.** Representative flow plots, gated into quadrants, of the full panel of eGFP-targeting bioPROTACs screened. Increased mCherry expression indicates successful transfection and reduced eGFP signal indicates degradation.

**E.** Mean fluorescent intensity (MFI) of flow cytometry data in eGFP cells. Dunnett’s multiple comparisons test indicates significant differences between degraders and the controls. Error bars indicate mean ± SD of $n = 3$ independent biological repeats. Significance value: * = $P \leq 0.05$; ** = $P \leq 0.01$; **** = $P \leq 0.0001$ (compared with vhh GFP4: mCherry = <0.0001; βTrCP = <0.0001; CHIP = 0.0005; COP1 = <0.0001; CRBN = <0.0001; KEAP1 = <0.0001; MDM2 = 0.0335; SIAH1 = <0.0001; SKP2 = >0.9999; SPOP = 0.0026; VHL = <0.0001).

**F.** Quantitation of eGFP intensity in single cells across the bioPROTAC panel for cyclin T1-eGFP and eGFP cell lines. Images were collated using FiJi. eGFP intensity for mCherry-positive cells is plotted relative to treatment with GFP-nanobody only ($n=1$ in >160 cells).

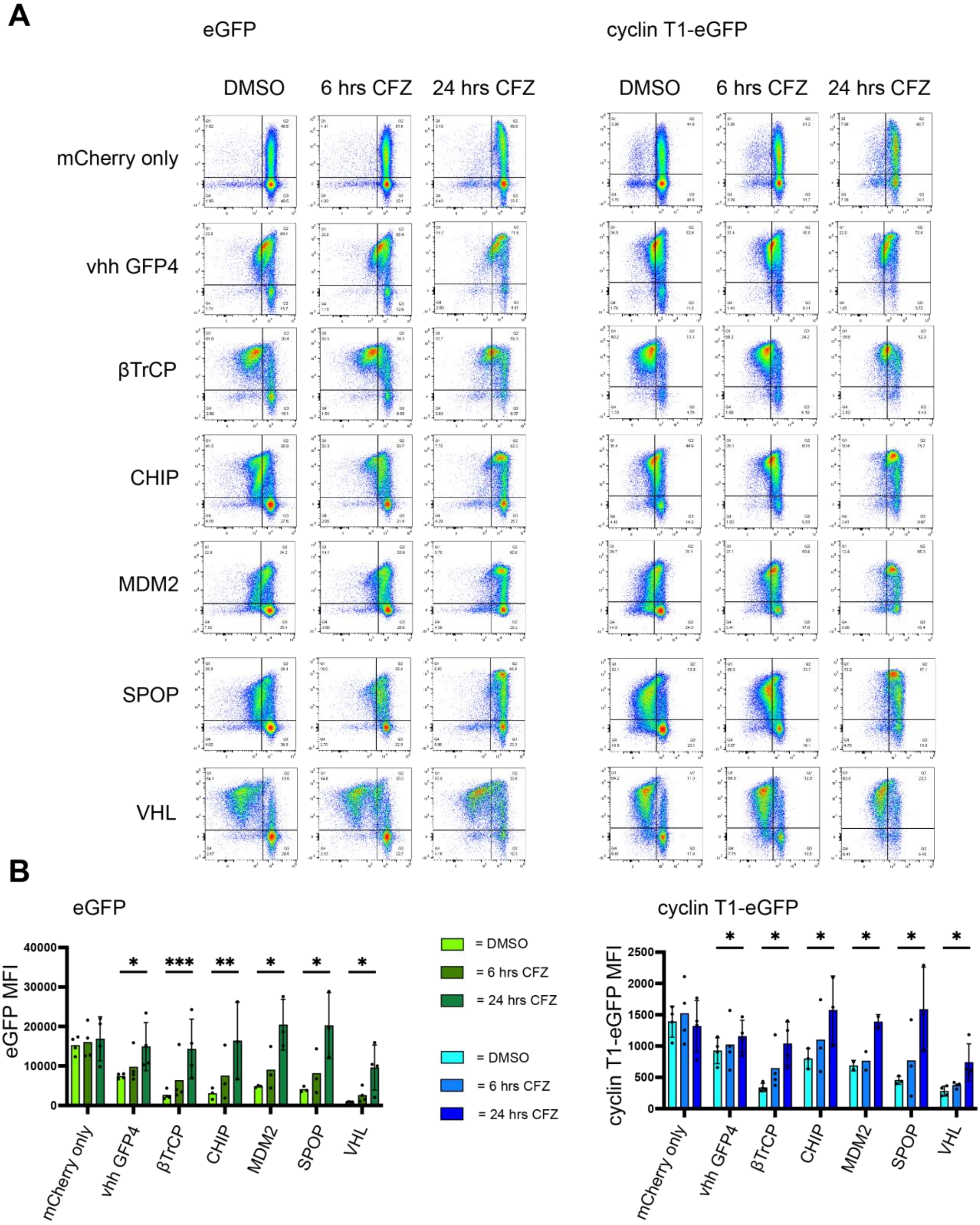


Supplementary Figure 2

#### Supplemental Figure 2: Rescue of cyclin T1-eGFP and eGFP after GFP-nanobody-based bioPROTACs using proteasome inhibition

**A.** Flow cytometry analysis of eGFP and cyclin T1-eGFP inducible cell lines 48 hours after transfection with a reduced panel of eGFP-targeting bioPROTACs with proteasome inhibition using carfilzomib (CFZ). Representative flow plots, gated into quadrants. Y axis = mCherry and X axis = eGFP. Increased mCherry expression indicates successful transfection and decreased eGFP signal indicated degradation.

**B.** Analysis of proteasome inhibition flow cytometry data. Error bars indicate mean ± SD of n = 3 independent biological repeats. Unpaired T tests were performed between the DMSO control and 24-hour CFZ treatment for each bioPROTAC. Significance values: ns = $P>0.05$; * = $P≤0.05$; ** = $P≤0.01$; *** = $P≤0.001$ (DMSO-control compared with 24-hour CFZ treatment. eGFP cell line: mCherry = 0.6116; vhh GFP4 = 0.026; βTRCP = 0.0005; CHIP = 0.003; MDM2 = 0.0194; SPOP = 0.0103; VHL = 0.0172. Cyclin T1-eGFP cell line: mCherry = 0.4587; vhh GFP4 = 0.0495; βTrCP = 0.0143; CHIP = 0.0215; MDM2 = 0.0215; SPOP = 0.0222; VHL = 0.0428).

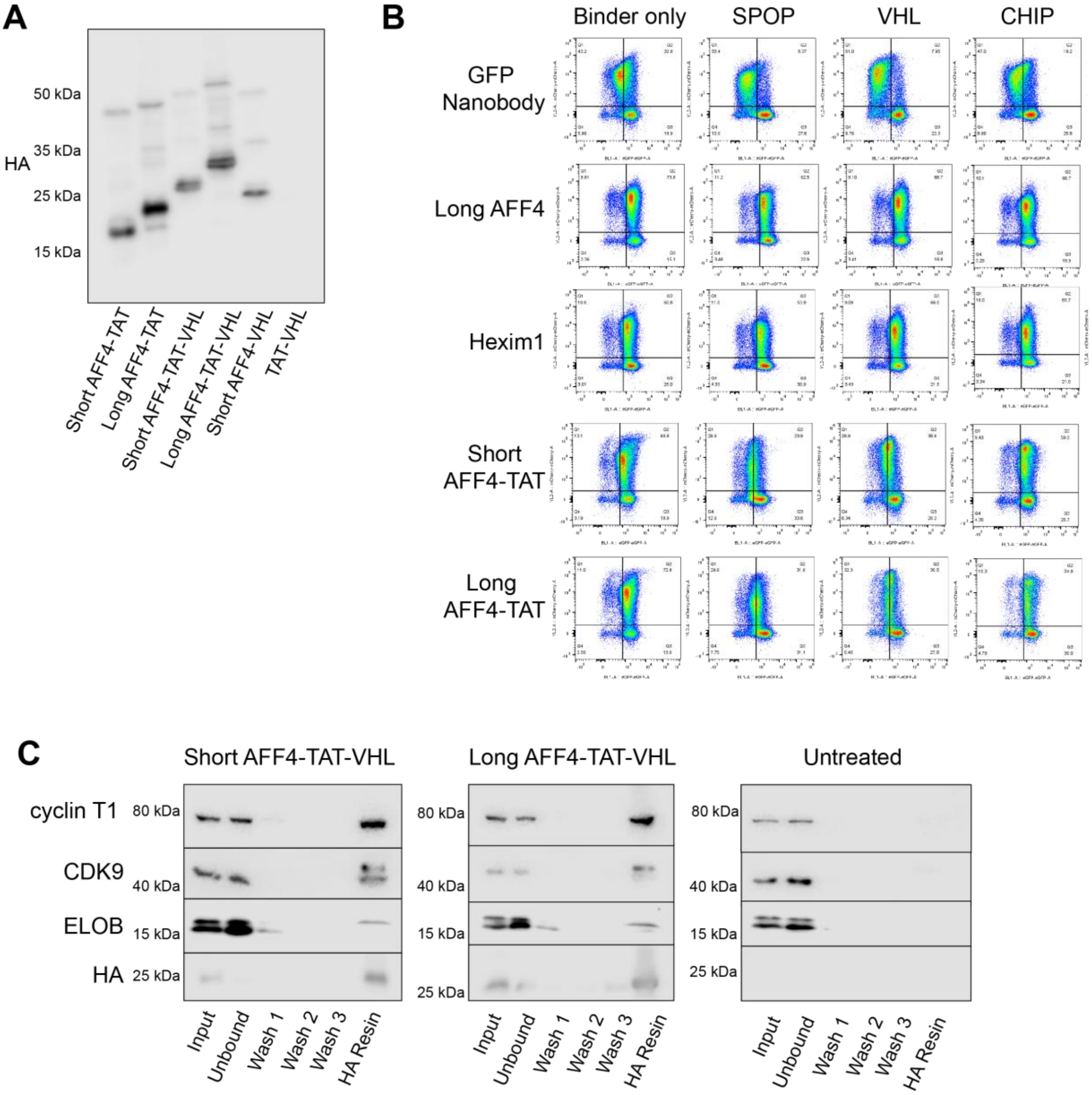


Supplementary Figure 3

**Supplemental Figure 3: Screening of cyclin T1-recruiting bioPROTACs based upon its natural interactome: expression, immunoprecipitation and degradation of cyclin T1-eGFP**

**A.** Western blot for HA tag, present at the N-terminus of the bioPROTAC panel, performed on lysate from HEK 293 cells transiently transfected with the VHL-based panel of bioPROTACs.

**B.** Flow cytometry analysis of **c**yclin T1-eGFP inducible cell lines 48 hours after transfection with a panel of **c**yclin T1-targeting bioPROTACs. Binding domains are indicated in the lefthand column and degradation domains in headings. Representative flow plots, gated into quadrants. Y axis = mCherry and X axis = eGFP. Increased mCherry expression indicates successful transfection and decreased eGFP signal indicates degradation.

**C.** Western blot analysis of fractions from immunoprecipitation using HA agarose on lysate from HEK 293 cells transiently transfected with short and long AFF4-TAT-VHL alongside an untreated control.

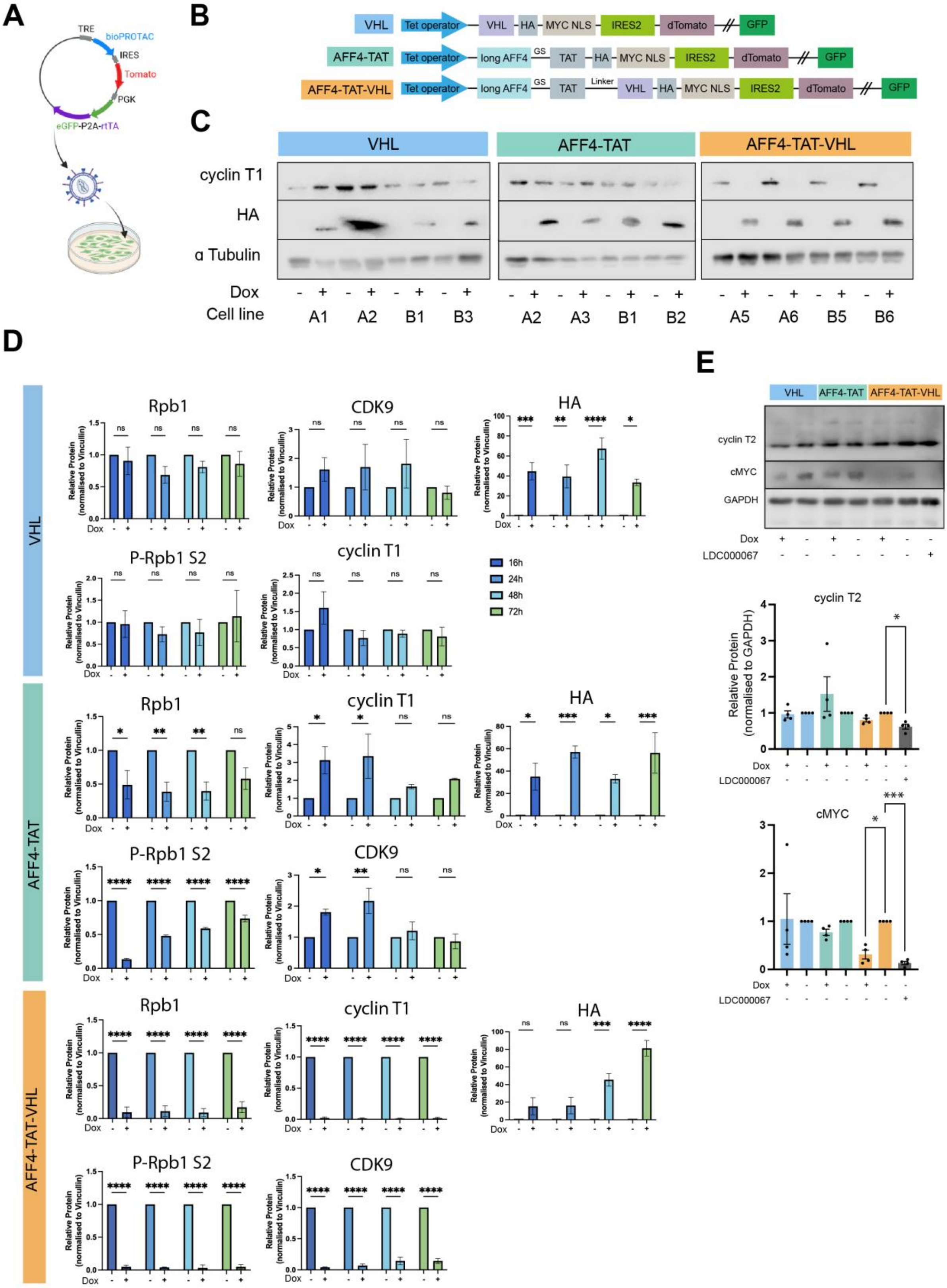


Supplementary Figure 4

#### Supplemental Figure 4: Development of A549 cell lines that are doxycycline-inducible for bioPROTAC expression and resultant changes in protein levels

**A.** Schematic showing lentiviral transduction of A549 cells with the doxycycline-inducible transfer plasmid.

**B.** Gene diagrams showing SIN40C.TRE.MCS.IRES.dTomato.PGK.sfGFP.P2A.Tet3G containing VHL, AFF4-TAT and AFF4-TAT-VHL.

**C.** Western blot of four independent stable cell clones for VHL, AFF4-TAT and AFF4-TAT-VHL without and with 24 hours of doxycycline induction.

**D.** Western blot quantification of Figure 3A from VHL, AFF4-TAT and AFF4-TAT-VHL cell clones without and with doxycycline induction between 16 and 72 hours. Error bars indicate mean ± SEM of n = 3 independent biological repeats. Šídák's multiple comparisons test indicates significant differences between dox-treated groups and the untreated controls. Significance values: ns = P>0.05; * = P≤0.05; ** = P≤0.01; *** = P≤0.001; **** = P≤0.0001 (compared with respective untreated controls: VHL group: Rpb1 16 h-dox-induced = 0.9697; 24 h-dox-induced = 0.2719; 48 h-dox-induced = 0.7123; 72 h-dox-induced = 0.8753. P-Rpb1 16 h-dox-induced = 0.9994; 24 h-dox-induced = 0.6269; 48 h-dox-induced = 0.7503; 72 h-dox-induced = 0.9528. Cyclin T1 16 h-dox-induced = 0.1825; 24 h-dox-induced = 0.8840; 48 h-dox-induced = 0.9919; 72 h-dox-induced = 0.9423. CDK9 16 h-dox-induced = 0.8078; 24 h-dox-induced = 0.7312; 48 h-dox-induced = 0.6110; 72 h-dox-induced = 0.9969. HA 16 h-dox-induced = 0.0008; 24 h-dox-induced = 0.0026; 48 h-dox-induced<0.0001; 72 h-dox-induced = 0.0010. AFF4-TAT group: Rpb1 16 h-dox-induced = 0.0265; 24 h-dox-induced = 0.0071; 48 h-dox-induced = 0.0081; 72 h-dox-induced = 0.0811. P-Rpb1 16 h-dox-induced<0.0001; 24 h-dox-induced<0.0001; 48 h-dox-induced<0.0001; 72 h-dox-induced<0.0001. Cyclin T1 16h-dox-induced = 0.0411; 24 h-dox-induced = 0.0215; 48 h-dox-induced = 0.8618; 72h-dox-induced = 0.5013. CDK9 16 h-dox-induced = 0.0426; 24 h-dox-induced = 0.0028; 48 h-dox-induced = 0.9246; 72 h-dox-induced = 0.9810. HA 16 h-dox-induced = 0.0342; 24 h-dox-induced = 0.0006; 48 h-dox-induced = 0.0487; 72 h-dox-induced = 0.0007. AFF4-TAT-VHL group: Rpb1 16 h-dox-induced<0.0001; 24 h-dox-induced<0.0001; 48 h-dox-induced<0.0001; 72 h-dox-induced<0.0001. P-Rpb1 16 h-dox-induced<0.0001; 24 h-dox-induced<0.0001; 48 h-dox-induced<0.0001; 72 h-dox-induced<0.0001. Cyclin T1 16 h-dox-induced<0.0001; 24 h-dox-induced<0.0001; 48 h-dox-induced<0.0001; 72 h-dox-induced<0.0001. CDK9 16 h-dox-induced<0.0001; 24 h-dox-induced<0.0001; 48 h-dox-induced<0.0001; 72 h-dox-induced<0.0001. HA 16 h-dox-induced = 0.4260; 24 h-dox-induced = 0.3644; 48 h-dox-induced = 0.0005; 72 h-dox-induced<0.0001).

**E.** Western blot analysis (left) and quantification (right) of cyclin T2 and cMYC relative to GAPDH after 24 hours of treatment. Error bars indicate mean ± SEM of n = 4 independent biological repeats. Šídák's multiple comparisons test indicates significant differences between dox-treated groups and the untreated controls. Significance values: ns = P>0.05; * = P≤0.05; ** = P≤0.01; *** = P≤0.001; **** = P≤0.0001 (compared with respective untreated controls: cyclin T2: VHL = 0.9938; AFF4-TAT = 0.8238; AFF4-TAT-VHL = 0.122; LDC000067 =0.0465; cMYC: VHL =>0.9999; AFF4-TAT = 0.1494; AFF4-TAT-VHL = 0.0192; LDC000067 = 0.0006).

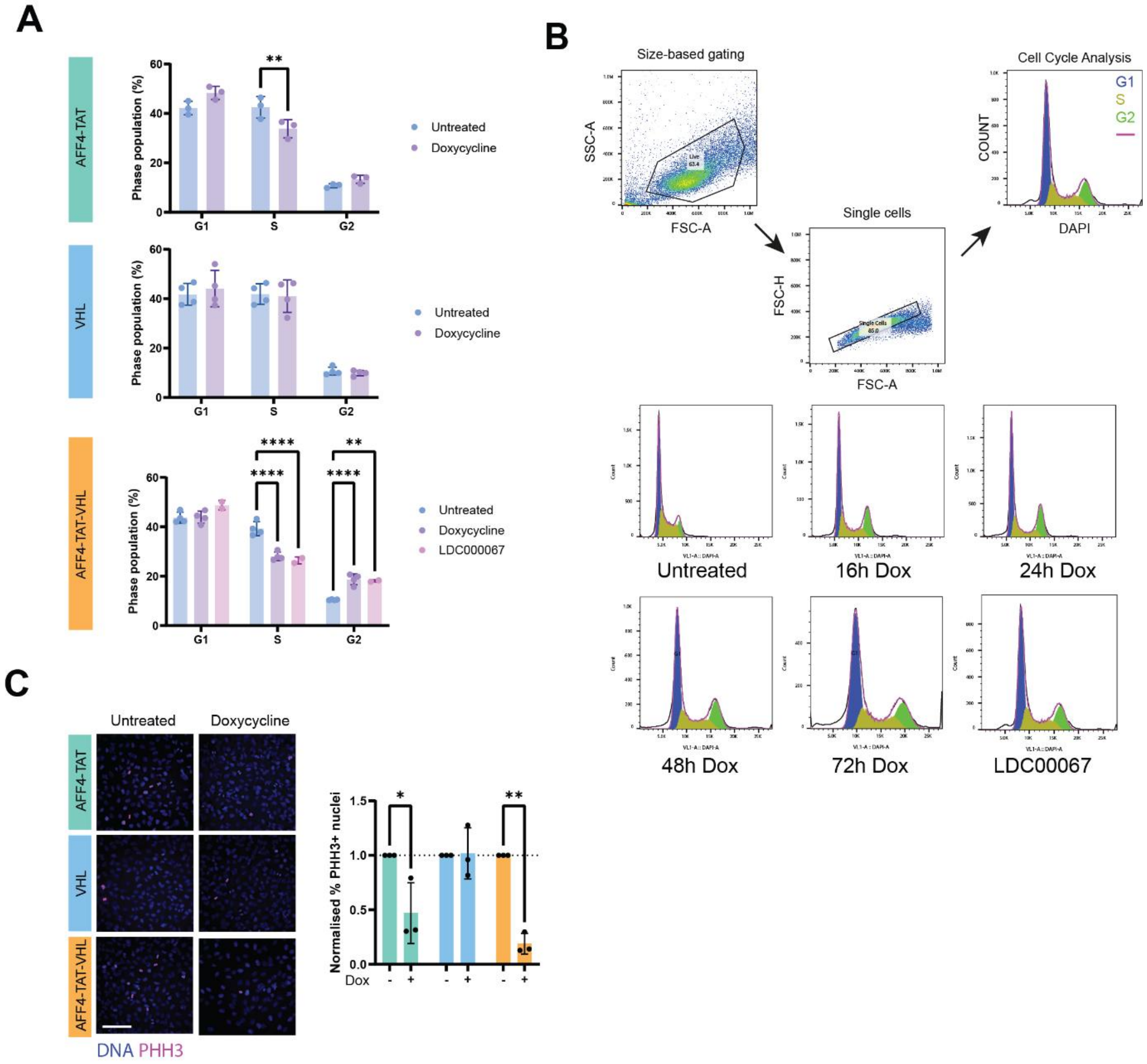


Supplementary Figure 5

#### Supplemental Figure 5: Cell cycle analysis of doxycycline-inducible VHL, AFF4-TAT and AFF4-TAT-VHL cells

**A.** Flow-cytometric cell-cycle profiling of doxycycline-inducible VHL, AFF4-TAT and AFF4-TAT-VHL cells using DAPI DNA-content staining. Cells were untreated or treated with doxycycline for 16 hours before analysis; AFF4-TAT-VHL cells were also treated with LDC000067 for 16 hours, as indicated. Fractions of cells in G1, S and G2 were quantified. Error bars indicate mean ± SEM of $n = 4$ (AFF4-TAT $n = 3$) independent biological repeats. Šídák's multiple comparisons test indicates significant differences between treatments and the controls. Significance values: ns =

$P>0.05$; * = $P≤0.05$; ** = $P≤0.01$; *** = $P≤0.001$; **** = $P≤0.0001$ (compared with respective untreated controls: VHL dox-induced in G1 = 0.8786; S = 0.9925; G2 = 0.9940. AFF4-TAT dox-induced in G1 = 0.0677; S = 0.0098; G2 = 0.6392. AFF4-TAT-VHL dox induced in G1 = 0.9984; S<0.0001; G2<0.0001. AFF4-TAT-VHL LDC000067-treated in G1 = 0.0779; S<0.0001; G2 = 0.0027).

**B.** Flow-cytometry gating strategy for cell-cycle analysis. After size-based gating (FSC-A versus SSC-A), singlets were selected (FSC-H versus FSC-A), and DNA-content histograms were generated from DAPI staining, including G1 phase (blue), S phase (yellow), and G2 phase (green). Representative histograms are shown for untreated cells and for cells treated with doxycycline for between 16 and 72 hours, or with LDC000067 for 16 hours.

**C.** Representative images and quantification of phospho-histone H3 (PHH3)-positive nuclei in VHL, AFF4-TAT and AFF4-TAT-VHL cells treated without or with doxycycline for 16 hours. DNA is shown in blue and PHH3 in magenta. Error bars indicate mean ± SEM of n = 3 independent biological repeats. Šídák's multiple comparisons test indicates significant differences between treatments and the controls. Significance values: ns = $P>0.05$; * = $P≤0.05$; ** = $P≤0.01$; *** = $P≤0.001$; **** = $P≤0.0001$ (compared with respective untreated controls: VHL dox-induced = 0.9987; AFF4-TAT dox-induced = 0.0166; AFF4-TAT-VHL dox-induced = 0.0020).

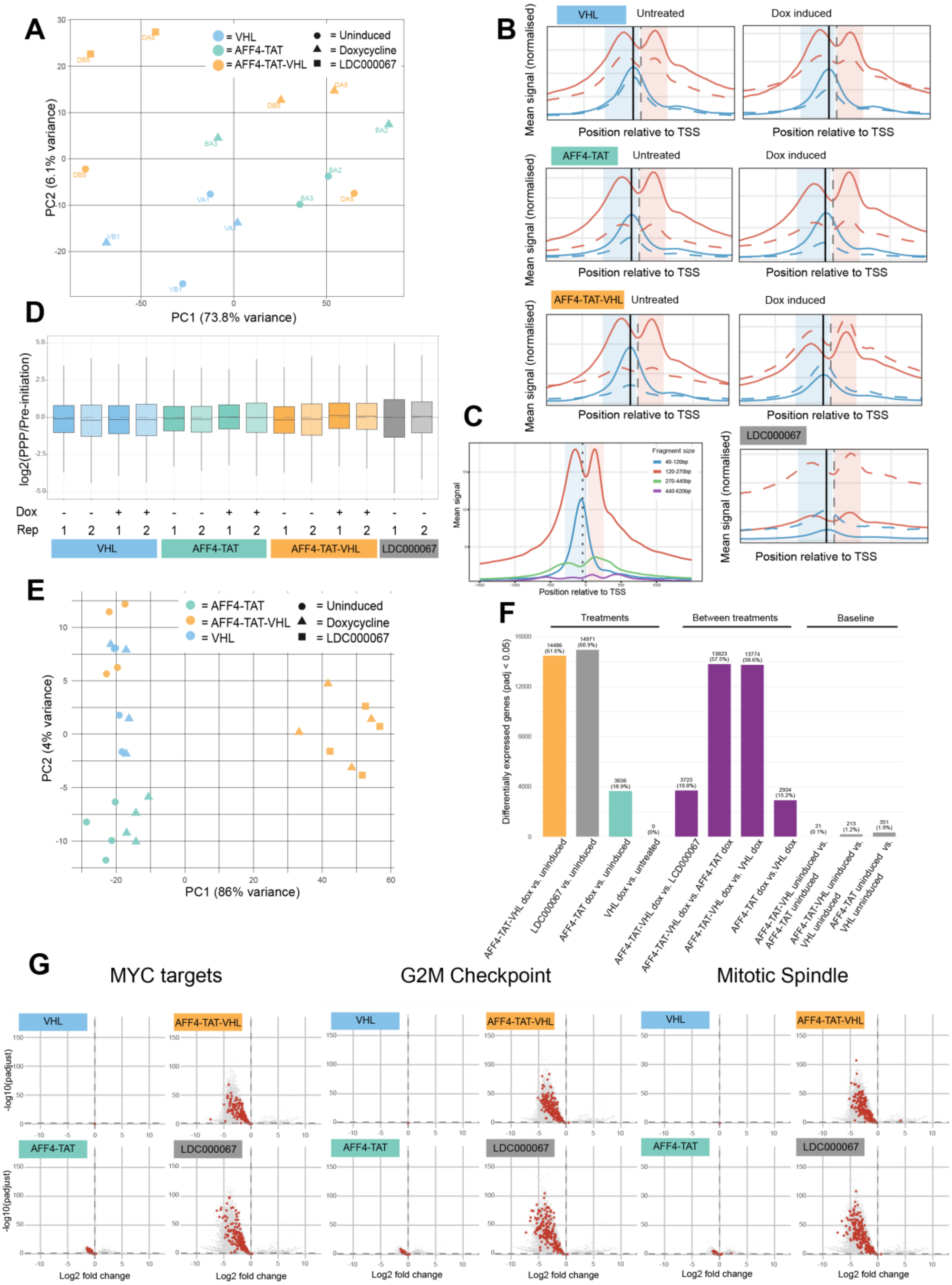


Supplemental Figure 6

### Supplemental Figure 6: Transcriptional analysis of transcription after cyclin T1 degradation

**A.** Principal Component Analysis (PCA) of CUT&RUN samples.

**B.** Schematic diagram showing RNA Pol II footprint around the TSS for different fragments lengths obtained from CUT&RUN. Individual replicates are shown with a dashed or filled line.

**C.** Schematic diagram showing RNA Pol II footprint around the TSS for different fragments lengths obtained from CUT&RUN. The TSS is defined by the 40-120bp fragment peak. The pre-initiation peak is classified as -250bp to +50bp relative to the TSS (shaded blue) and the PPP peak is defined as +75bp to +300bp relative to the TSS (shaded red).

**D.** Comparison of the ratio of the pre-initiation peak to the promotor-proximal pause peak across treatment conditions for individual replicates.

**E.** PCA analysis of bulk RNA-seq samples.

**F.** Differential gene expression between sample groups between different treatments, between treatments (purple) and between untreated baselines (blue).

**G.** Volcano plots showing differential expression between AFF4-TAT-VHL, AFF4-TAT and VHL dox-activated cells, and LCD000067 treated cells, with their untreated counterparts after 24 hours. Genes from selected Hallmark gene lists are highlighted in red.

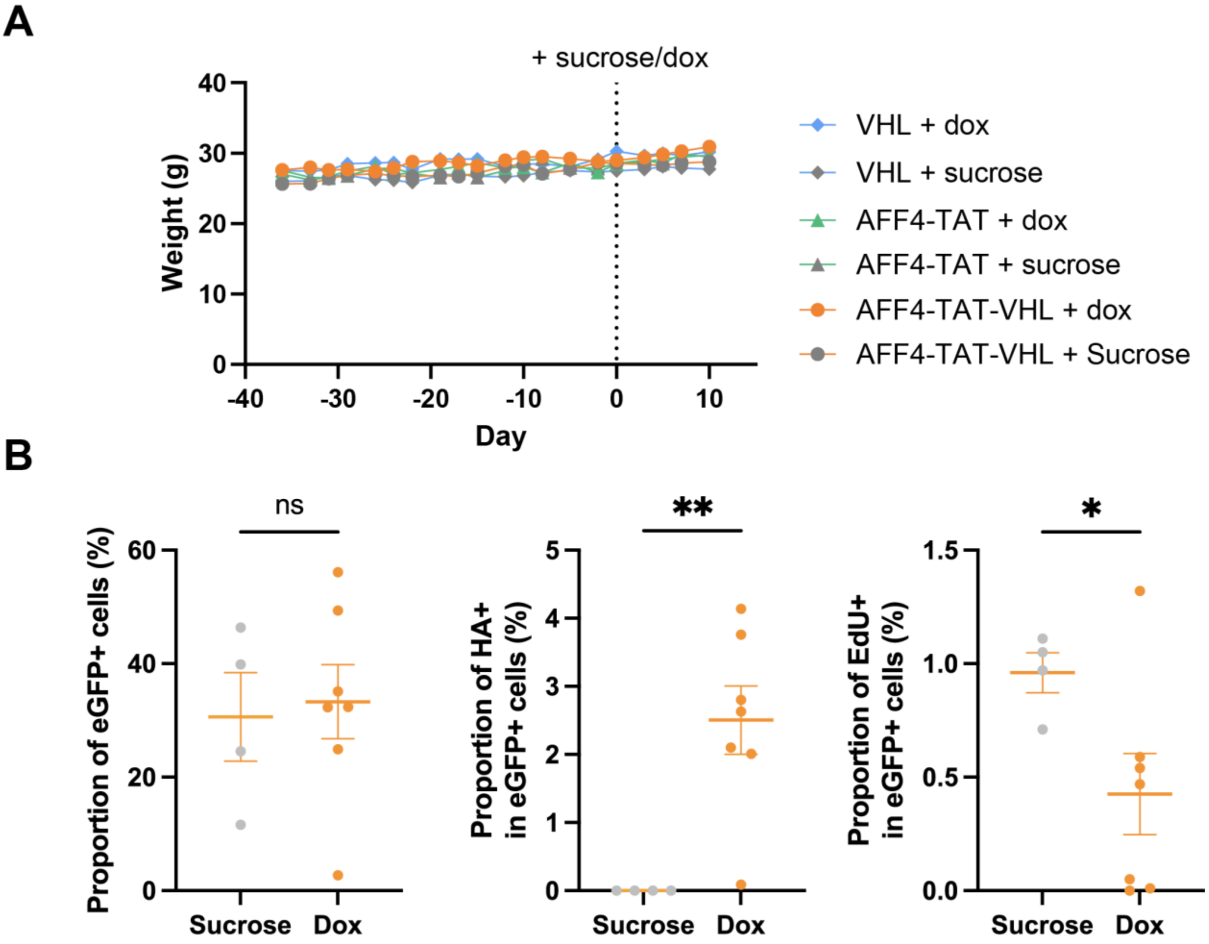


Supplementary Figure 7

#### Supplemental Figure 7: In vivo tumour study

**A.** Average body weights of mice in the indicated treatment groups of VHL (blue), AFF4-TAT (green), and AFF4-TAT-VHL (orange) were monitored every 2-3 days throughout the experiment, prior to tumour size measurements. Data are presented as mean ± SEM.

**B.** Quantification of GFP-positive cells and the percentages of HA-positive and EdU-postive in GFP-positive cells after 3-day administration of doxycycline or sucrose water in AFF4-TAT-VHL groups. Data are represented by 7 dox-treated tumours and 4 sucrose-treated tumours and are presented as mean ± SEM. Welch’s unpaired ttest indicates significant differences between dox and the sucrose controls. Significance values: ns = $P>0.05$; * = $P≤0.05$; ** = $P≤0.01$; *** = $P≤0.001$; **** = $P≤0.0001$. (compared with respective sucrose controls in GFP-positive proportions: AFF4-TAT-VHL dox-induced = 0.8012; for HA-positive in GFP-postive cells: AFF4-TAT-VHL dox-induced = 0.0025; for EdU-positive in GFP-positive cells: AFF4-TAT-VHL dox-induced = 0.0268).
